# Molecular Basis of Activity Regulation of Human Ribonucleotide Reductase by a Protein-based Regulator

**DOI:** 10.64898/2026.12.08.772292

**Authors:** Gerardo M. Perez Goncalves, Kelsey R. Miller-Brown, Alexei Arnaoutov, Mary C. Dasso, Catherine L. Drennan

## Abstract

Human ribonucleotide reductases (RNR) reduce ribonucleotides, the building blocks of RNA, to deoxyribonucleotides, the building blocks of DNA. Catalysis requires radical transfer from the radical-storage β_2_ subunit to the catalytic α_2_ subunit that houses the active site. The cellular ATP/dATP ratio regulates RNR activity. ATP upregulates activity whereas dATP inhibits activity through the formation of stable α_6_-dATP ring structures that block radical transfer with the β_2_ subunit. Metazoan RNRs also have protein-based activity regulators although the molecular basis for this regulation has been enigmatic. Here we use cryogenic electron microscopy to obtain the structure of the protein-based activity regulator IRBIT (IP_3_ receptor binding protein released with inositol 1,4,5-triphosphate) bound to human RNR. We find that IRBIT addition to α_6_-dATP induces one α_6_-dATP ring to stack on top of a second α_6_-dATP ring. These stacked rings are bridged by three lobes of density that cannot be accounted for by RNR subunits alone, but fit IRBIT dimers. Analysis of particle heterogeneity indicates that higher IRBIT occupancy correlates with a shorter distance between the rings, suggesting that IRBIT binding clamps the two α_6_-dATP rings together, further sequestering the α_2_ subunit from the β_2_ subunit. Notably, our structural data also show that IRBIT associates with RNR’s dATP-binding regulatory domains, providing a molecular explanation for previous work showing that dATP was necessary for IRBIT-RNR complex formation. In short, our data suggest that IRBIT enhances dATP inhibition of RNR by locking α_2_ away from β_2_ in the form of stacked α_6_-dATP rings.

**Significance Statement:** Cancers are defined by uncontrolled cellular division, necessitating a constant supply of dNTPs for genomic replication. Ribonucleotide reductase (RNR) is the sole enzyme capable of reducing ribonucleotides to deoxyribonucleotides, making it a clear antineoplastic target. Several FDA approved chemotherapies target RNR, taking advantage of mechanism-based inhibition or allosteric inhibition. However, eukaryotic RNRs have an additional layer of enzymatic control afforded by protein-based regulators, but the mechanism of how these proteins regulate enzymatic activity is not well understood. Here, we use cryogenic electron microscopy to solve the first structure of a regulator protein bound to human RNR. Our analysis provides clear evidence for how protein-based regulation of RNR occurs and is the first step towards developing new therapeutics.

## Introduction

High-fidelity DNA replication and repair is necessary for the maintenance of genomic stability, with deficiencies in either of these processes being hallmarks of many human cancers (1, 2). An essential component of genomic stability is the maintenance of a balanced pool of deoxyribonucleotides (dNTPs) to use in DNA replication and repair (3, 4). dNTP pools are maintained in large part through the regulation of the enzyme **r**ibo**n**ucleotide **r**eductase (RNR) (1). RNR holds a unique position in the cell, as it is the sole enzyme capable of *de novo* deoxyribonucleotide generation (**Fig 1A**) (3).

**Figure 1.**
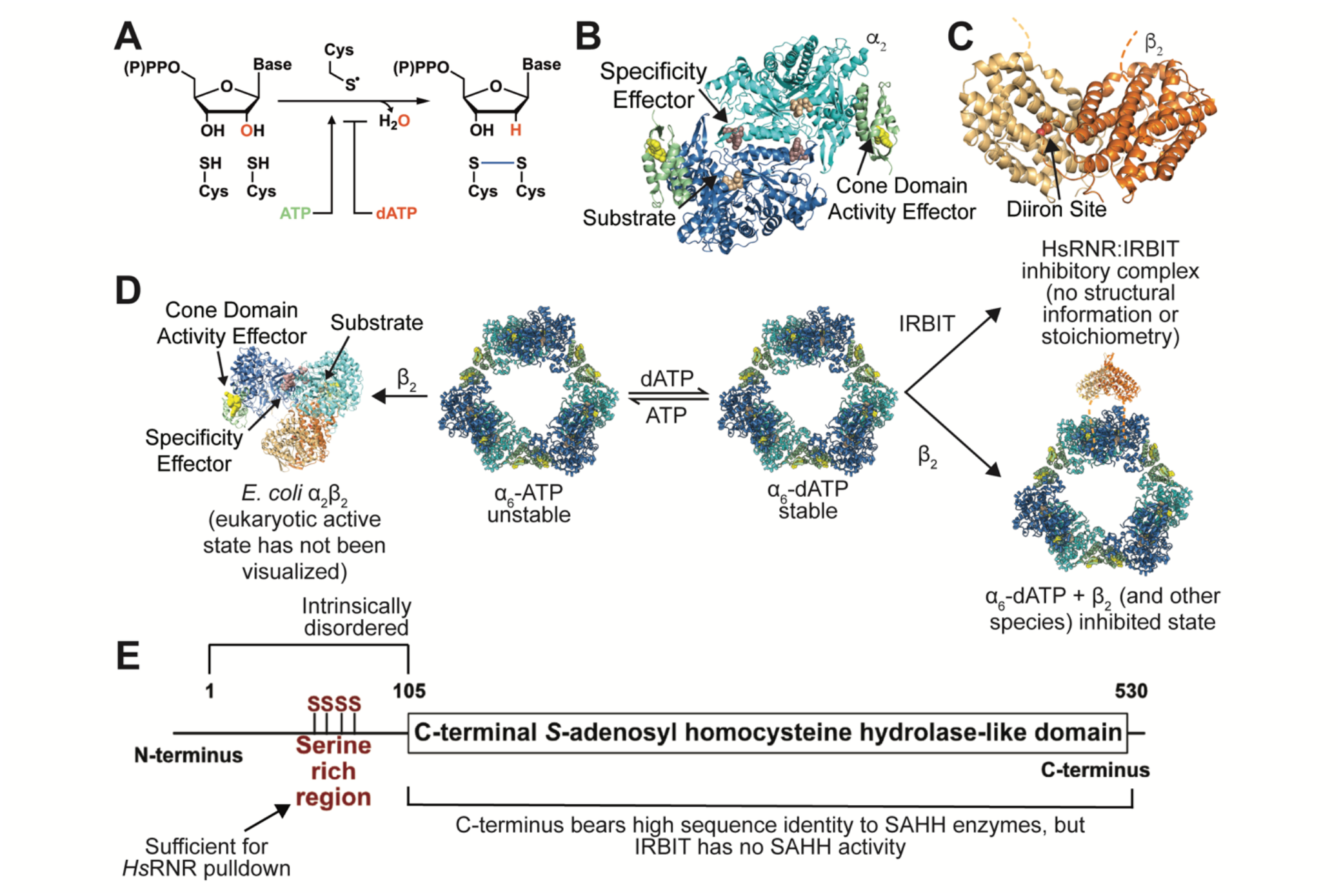
Class Ia RNRs employ two subunits to convert ribonucleotides to deoxyribonucleotides in a reaction that is regulated by ATP, dATP, and the protein-based regulator IRBIT. **A.** The radical reaction of RNR. **B.** *Hs*RNR is composed of two homodimeric subunits. α_2_ (PDB: 6AUI, cyan and blue with cone domains in green) contains the active site, the activity effector binding site, and the specificity effector binding site as labelled. **C.** β_2_ (PDB: 2UW2, orange and tan) contains the tyrosyl radical diiron cofactor (red spheres), and the C-terminal disordered tails (dashed lines) that are essential for catalysis. **D.** An active α2β_2_ state (far left) interconverts with an unstable α_6_-ATP ring structure in the presence of ATP. dATP shifts equilibrium to more stable α_6_-dATP ring structure, which is inactive state even in presence of the β_2_ subunit (far ring bottom). **E.** Schematic of a protein-based inhibitor of human RNR called IRBIT.

RNRs are conserved across the tree of life, with functional RNR coding genes found even in some viruses (5). RNRs are classified into three major subclasses depending on the source of the radical used in catalysis (3). Aerobic bacteria and all eukaryotes encode class Ia RNRs. This class of RNRs is composed of two subunits: a catalytic (α_2_) subunit and a radical storage (β_2_) subunit (**Fig 1B, C**) (6, 7). The α_2_ subunit contains the active site, which houses a cysteine residue that must be converted to a thiyl radical to initiate catalysis, and two additional cysteines that provide reducing equivalents for substrate reduction (**Fig 1A,B)** (8). The β_2_ subunit contains the di-iron tyrosyl cofactor necessary for catalysis (**Fig 1C**) (6, 9). For the radical to travel to the active site, the two subunits must physically interact to form an active α_2_β_2_ oligomer that allows for long range radical transfer (**Fig 1D**) (8–12). Upon formation of this oligomer, a proton-coupled electron transfer (PCET) pathway is established that allows the radical to travel to the active site to form the catalytically essential thiyl radical (8–12).

Along with the active site, the α_2_ subunit contains two distinct nucleotide binding sites that regulate the specificity and the overall activity of the enzyme (13–15). The allosteric specificity site (**Fig 1B**) lies at the α_2_ dimerization interface, where the binding of dNTPs influences the preference to bind one of the NDP substrates for reduction at the active site (13, 15, 16). Studies carried out with the prototypic class Ia RNR from *E. coli* have defined specific substrate-effector pairs and structural elements that are essential to the communication between the specificity and active sites (14, 17, 18). The importance of these structural elements has been punctuated by *in vivo* studies done in *E. coli* and budding yeast (*S. cerevisiae*), showing that mutations in residues that facilitate communication between the specificity and active sites result in deregulation of RNR activity and mutator phenotypes due to dNTP pool imbalances (19–24).

The second site of allosteric regulation is found at the N-terminus of the α_2_ subunit in a ∼90 residue region called the cone domain (**Fig 1B**) (15). Binding of dATP or ATP in the cone domain results in inhibition or restoration of enzyme activity, respectively (14). In class Ia RNR from *E. coli*, oligomeric state interconversions are involved in this regulation of enzyme activity (25–29). In particular, dATP binding shifts the conformational equilibrium towards an inhibited heterooctameric α_4_β_4_ ring, whereas ATP binding shifts the conformational equilibrium towards an active heterotetramer α_2_β_2_ oligomer (16, 25–27). Residue substitutions at the *E. coli* α_4_β_4_ interface that prevent ring formation result in the loss of dATP-based inhibition *in vitro* and mutator phenotypes *in vivo* (30, 31).

Class Ia RNRs from eukaryotes have likewise been found to be activated by ATP and inhibited by dATP *in vitro*, but the molecular mechanisms involved appear to be different than the *E. coli* class Ia RNR (32–36). In all characterized eukaryotic RNRs, the treatment of ATP and dATP results in the formation of homohexameric α_6_ rings (**Fig 1D**) (32–36). The addition of the β_2_ subunit to α_6_-ATP rings results in decomposition of the ring into a catalytically competent state (**Fig 1D**). In contrast, the addition of the β_2_ subunit to an α_6_-dATP ring does not perturb the ring, and ring structure is inactive (**Fig 1D**). With a ∼60 Å-wide ring opening, the ∼80 Å-wide β_2_ subunit cannot fit or adopt the proper orientation for inter-subunit radical transfer (25, 33, 37). The source of the differential ring stability that allows α_6_-ATP rings, but not α_6_-dATP rings, to be converted by β_2_ to an active state is still an open question. Treatment of COS-9 cells with the FDA-approved chemotherapeutic pro-drug clofarabine (ClF), a dATP mimic, also results in the formation of α_6_ rings. α_6_-CIF rings are sufficiently stable that they can be isolated intact from lysate (34). The latter result supports the presence of α_6_ rings *in vivo* (34).

Moreover, eukaryotic RNRs have protein-based activity regulators that bacterial class Ia RNRs lack. *S. cerevisiae* and fission yeast (*S. pombe*) contain the proteins Sml1 (**s**uppressor of ***m****ec**1*** **l**ethality) and Spd1 (**S**-**p**hase **d**elaying **p**rotein **1**), respectively, which have been found to be inhibitors of their respective RNRs (38–40). A study carried out by the Thelander group showed that the Sml1 protein binds to mouse RNR but does not inhibit *S. cerevisiae* RNR (*Sc*RNR) (41). There is no structure of Sml1 bound to *Sc*RNR, and the molecular basis for Sml1 inhibition of *Sc*RNR has not been fully established, but data suggest that Sml1 may interfere with re-reduction of the active site disulfide (42). Changes in the phosphorylation of Sml1 are correlated with cell-cycle activity of *Sc*RNR (43). Sml1 phosphorylation is present during the S-phase and after DNA damage, and results in Sml1 degradation, leading to *Sc*RNR activation. During other cell-cycle phases, Sml1 lacks phosphorylation and can bind and inhibit *Sc*RNR.

Recent work from the Dasso lab established the protein IRBIT (**I**P_3_ **r**eceptor **b**inding protein released with **i**nositol 1,4,5-**t**riphposphate binding) as a protein-based activity regulator of metazoan RNRs, much like how Sml1 and Spd1 are protein-based activity regulators of budding and fission yeast, respectively (44). IRBIT is a ∼55 kDa protein (**Fig 1E**) composed both an N-terminal intrinsically disordered region (residues 1-105) and a C-terminal region (residues 106-530) that bears high sequence homology to *S*-adenosyl homocysteine hydrolases (SAHH) (45). However, IRBIT lacks SAHH activity (45, 46). IRBITs have high sequence conservation across metazoans and the interaction between IRBIT and RNR is not species-specific: human IRBIT can interact with *Drosophila melanogaster* and *Xenopus laevis* α_2_ subunits (44). The N-terminal disordered region of IRBIT contains a ∼20 amino acid site that is sufficient to bind human RNR (*Hs*RNR) in the presence of allosteric inhibitor dATP (44). As assayed by filter-binding, IRBIT appears to decrease the *k_off_* for dATP from the α subunit of human RNR (44). Functionally, IRBIT enhances the inhibition conferred to human RNR by dATP, observed to be a roughly 1.25 fold to 10 fold enhancement when assaying for CDP or UDP reductase activity, respectively (44).

The interaction between IRBIT and RNR has been found to be relevant for cell physiology and tissue differentiation. The deletion of IRBIT in HeLa cells results in the lengthening of time between one M-phase to the next M-phase, and also results in the perturbation of dNTP pools in different cell cycle phases (44, 46). In the *Drosophila melanogaster* midgut, this same deletion results in the accumulation of undifferentiated cells (46). This phenotype is rescued by the expression of IRBIT^WT^ but is not rescued by the expression of an IRBIT variant that has a deletion in the ∼20 amino acid N-terminal RNR binding site (46). These two observations highlight the IRBIT-RNR interactions as important to the maintenance of cellular physiology, giving motivation for further study.

One key difference between IRBIT and the better characterized budding yeast Sml1 protein is that IRBIT binding to *Hs*RNR requires the presence of allosteric inhibitor dATP, whereas the yeast Sml1 protein can bind to RNR in the presence of either allosteric RNR effector ATP or dATP (44, 47). For IRBIT, the presence of dATP leads to formation of the IRBIT-*Hs*RNR complex, whereas the presence of ATP dissolves that complex (44). Interestingly, the ATP sensitivity of the complex depends on the phosphorylation state of IRBIT. IRBIT-*Hs*RNR complexes made with IRBIT variants that have phosphomimetic substitutions (S/T to D) are not perturbed by ATP addition, consistent with phosphorylation increasing the strength of the IRBIT-*Hs*RNR interaction (44).

In this study, we use mass photometry, negative stain EM, and cryo-EM to understand how a protein-based regulator can impact *Hs*RNR activity. We observe evidence of a stable interaction between IRBIT and α_6_-dATP rings by mass photometry. Negative stain EM and cryo-EM suggest the formation of a *Hs*RNR complex that is distinct from those previously observed with allosteric activity regulators dATP and ATP. Additionally, the 3D cryo-EM reconstruction suggests a clear role for the C-terminal 400-amino acid residue region of IRBIT and for the RNR α subunit cone domain in the formation of the IRBIT-*Hs*RNR complex. These structural data provide us with insights into how IRBIT regulates *Hs*RNR activity.

## Results

### The addition of IRBIT to α_6_-dATP rings results in the formation of large oligomers

To confirm that our insect cell expressed *Hs*RNR α subunit and IRBIT form a complex with dATP and to investigate the stoichiometry of that complex, we turned to mass photometry. We first examined insect cell expressed IRBIT on its own and then the insect cell expressed RNR α subunit with dATP on its own. Based on prior work on IRBIT, we expected to see either IRBIT dimers (120 kDa) or IRBIT tetramers (240 kDa) (**Fig 2A**). We saw both dimer and tetramer, but the proportion of dimer was higher (**Fig 2B**) (48). For the RNR α subunit with 100 μM dATP, we expected to see some α_2_ dimer (180 kDa) but mostly α_6_-dATP hexamers (540 kDa) based on previous studies (Fig. 2*A*) (33, 36, 37). Again, our observations were consistent with predictions with ∼60 – 70% of all counts were attributed to α_6_-dATP rings (Fig. 2*C*). Due to the biochemical studies showing IRBIT binding as dATP-dependent, we then prepared samples for mass photometry by adding IRBIT to pre-formed α_6_-dATP rings (44). We predicted that IRBIT would bind to the α_6_-dATP hexamers either as one IRBIT_2_ to one α_2_ (900 kDa) or one IRBIT_4_ to one α_2_ (1260 kDa) (**Fig 2A**). A shift to higher molecular weight than 540 kDa indicated complex formation between IRBIT and an α_6_-dATP hexamer, but the molecular weights observed did not match our predictions. One or two broad peaks appeared in all samples (**Fig 2D**, **S1A-C**). For incubations with equimolar α:IRBIT or 1.5-fold excess IRBIT, we saw two peaks, with one peak at ∼1100 kDa, and the second peak was at ∼1500 kDa (**Fig 2D**, **S1A**). For incubations with 5-fold excess IRBIT or 5-fold excess α_2_ subunit, we saw a single, weak peak at ∼1500 kDa (**Fig S1B and C**). Although the observed peaks did not match the predictions, we still saw peaks larger than an α_6_-dATP alone, suggesting complex formation between IRBIT and α_6_-dATP. Notably, the presence of the RNR β_2_ subunit is not required for complex formation.

**Figure 2.**
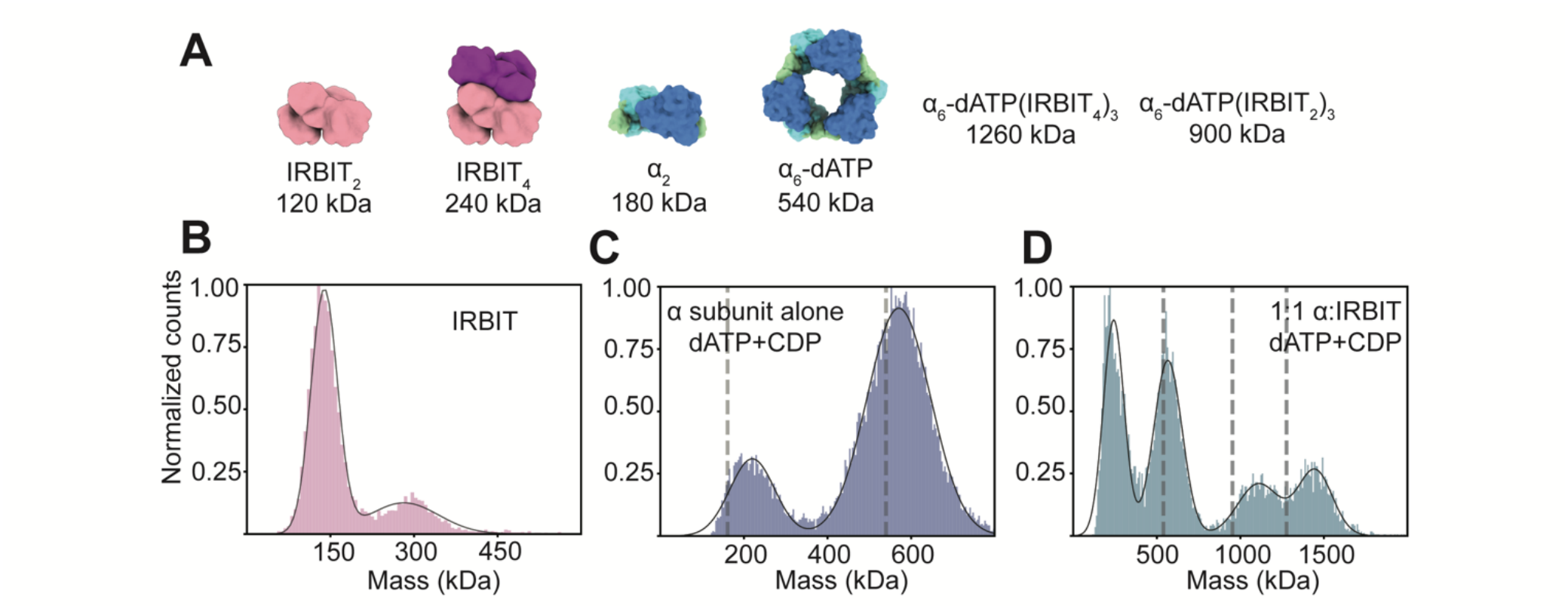
Mass photometry shows complex between α_6_-dATP and IRBIT. Histograms normalized counts vs molecular weight for mass photometry experiments with gaussian fits overlayed. **A.** Expected sizes of IRBIT alone, RNR α in the presence of dATP. and IRBIT-RNR complexes. **B.** IRBIT on its own is a mixture of dimers (120 kDa) and tetramers (240 kDa). **C.** RNR α incubated with 1 mM CDP and 100 uM dATP is a mixture of α_2_-dATP and α_6_-dATP. Dashed lines are drawn at 190 kDa, near the mass of an α_2_ dimer, and at 540 kDa, the mass of an α_6_-dATP hexamer. **D.** α subunit was incubated with 1 mM CDP and 100 uM dATP prior to incubation with equimolar IRBIT. Dashed lines are drawn at 540 kDa, the mass of an α_6_-dATP hexamer, 900 kDa, the mass of α_6_-dATP(IRBIT_2_)_3_, and 1260 kDa, the mass of α_6_-dATP(IRBIT_4_)_3_. Although protein complexes with higher molecular weights than α_6_-dATP (540 kDa) are observed indicating α-IRBIT complex formation, the predicted complexes are not a good fit to the data. The two major species that seem to form are at ∼1100 kDa and at ∼ 1500 kDa.

To observe the morphology of IRBIT-*Hs*RNR complexes, we used negative stain EM. We were able to visualize the IRBIT oligomers and α_6_-dATP rings (**Fig S2A and B**). The addition of IRBIT to α_6_-dATP rings resulted in the formation of particles different from those present in the samples of α_6_-dATP rings alone (**Fig S2C-F**). Conditions with equimolar α:IRBIT and 1.5-fold excess IRBIT clearly showed these new particles (**Fig S2C and D**). Conditions with either 5-fold molar excess of α_2_ subunit or 5-fold excess IRBIT also showed some complex formation, but it was much more difficult to see the complexes (**Fig S2E and F**). We believe this observation is due to the background provided by the IRBIT oligomers in the case of 5-fold molar excess IRBIT, and due to the low concentration of IRBIT for complex formation in the 5-fold molar excess of α subunit. Nonetheless, the negative stain EM results provided further evidence that there was a multiprotein complex formed between the α_6_-dATP rings and IRBIT.

### Cryogenic electron microscopy suggests a structure composed of stacked α_6_-dATP rings

To obtain a structure of the IRBIT-*Hs*RNR complex, we turned to cryogenic electron microscopy (cryo-EM). We collected a dataset with a 1:1 (α:IRBIT) molar ratio in the presence of dATP (Table S1). This dataset was processed to obtain a 4.5 Å resolution reconstruction of a dATP-IRBIT-*Hs*RNR complex (**Fig S3-S5**).

Particles of an IRBIT-*Hs*RNR complex were easily discernable on cryo-EM micrographs and looked like those observed by negative stain EM (**Fig. 3A**). 2D classification shows a “top” view of a hexameric ring that resembles the hexameric ring observed previously for the α subunit of *Hs*RNR in the presence of dATP (**Fig 3B and C**) (37). The “side” view, however, is distinct. Instead of the S-shape that is characteristic of the dATP-inhibited α_6_ ring (**Fig 3B**), 2D classification shows two S-shapes on top of one another (**Fig 3C**). These 2D classifications suggest that the complex has α_6_ rings stacked on top of each other, a previously unknown stoichiometry.

**Figure 3.**
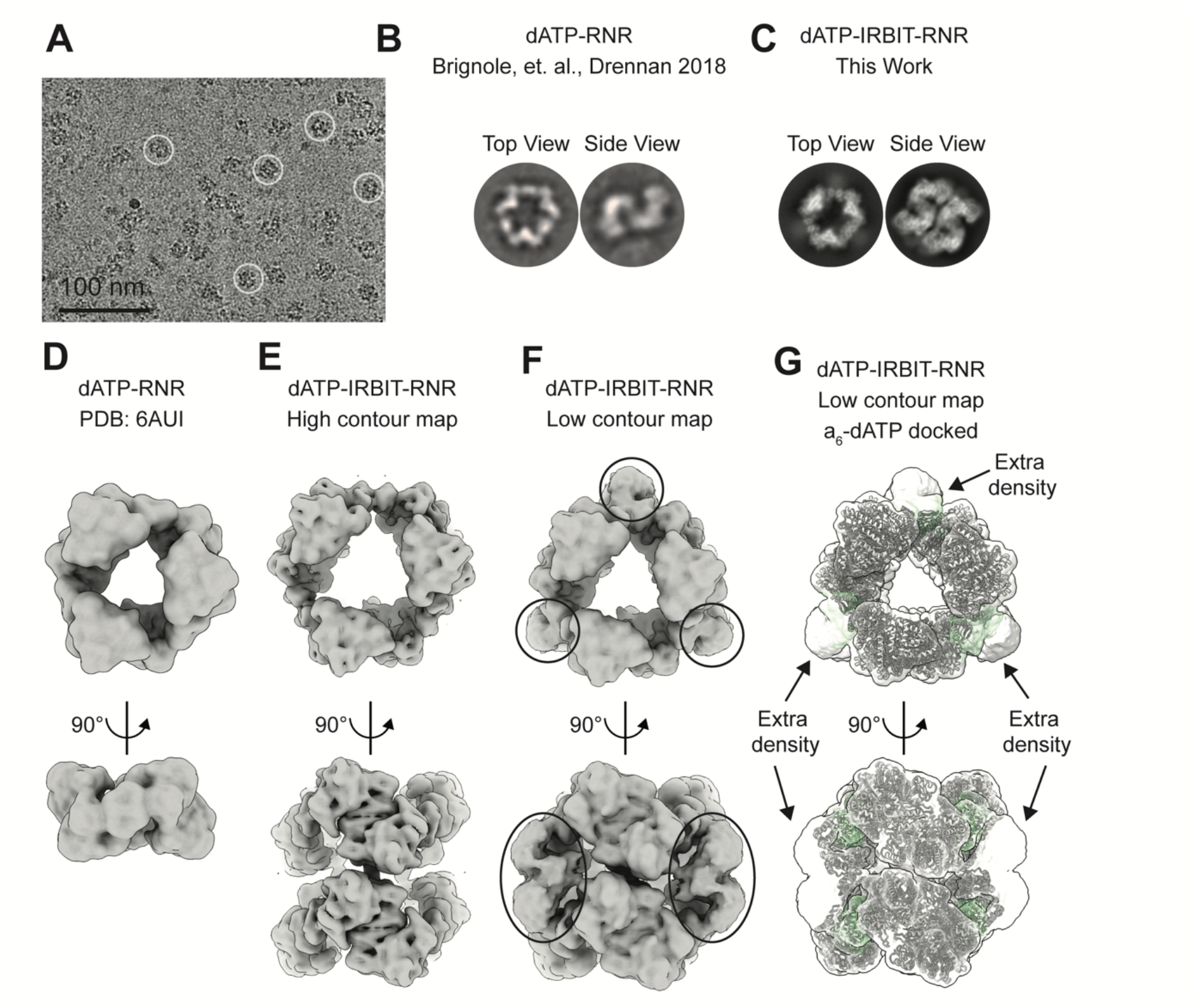
Cryo-EM of the α_6_:IRBIT complex shows presence of stacked α_6_-dATP rings. **A.** Representative cryo-EM micrograph with a 10 Å lowpass filter applied. Transparent white circles outline particles. **B.** 2D classes previously observed for *Hs*RNR. **C**. 2D classes observed in this study. **D.** Surface representation of the previously observed particle with *Hs*RNR in the presence of dATP (top and side view shown). **E.** Reconstructions from dataset A presented at a high contour level (top and side view shown). **F.** Reconstructions from dataset A at a lower contour level with additional density circled (top and side view shown). **G.** Same reconstruction and contour level as in panel (**F**) with α_6_-dATP rings (PDB: 6AUI) docked in. Arrows denote density that is not accounted for by the α_6_-dATP ring model.

The 3D reconstruction of the α_6_-dATP:IRBIT complex is also consistent with stacked α_6_ rings. In the view from the top, the map of the complex looks like that of α_6_-dATP alone (**Fig 3D and E**), but from the side, density for two rings is clearly present (**Fig 3E**). When the contour level of the map is decreased, additional density appears beyond that of the apparent stacked rings (**Fig 3F**). Two α_6_-dATP rings fit well into the ring-shaped density (**Fig 3G**) with the lower contour density remaining unoccupied (**Fig 3G**).

### The density unaccounted for by α_6_-dATP rings fits to IRBIT dimers, not tetramers

There is a deposited crystal structure of IRBIT in the Protein Data Bank that has an IRBIT dimer (IRBIT_2_) in the asymmetric unit with crystallographic symmetry generating an IRBIT tetramer (IRBIT_4_). The IRBIT dimer (IRBIT_2_) fits well into the unaccounted density, with three IRBIT_2_ binding to the stacked α_6_-dATP rings (**Fig 4A**). Furthermore, only the dimeric form of IRBIT can fit well into the unaccounted density, as the IRBIT tetramer would clash with the α_6_-dATP rings (**Fig 4B** and **C** and **Movie S1**). In other words, the cryo-EM map suggests a stoichiometry of (α_6_-dATP)_2_(IRBIT_2_)_3_ for the α_6_-dATP:IRBIT complex (**Fig 4A**). Another important note is that our map lacks density for residues 1-85 of the intrinsically disordered N-terminus of IRBIT (**Fig 1E**), residues that were also missing from the deposited crystal structure. However, the orientation of IRBIT in the cryo-EM density suggests that the N-terminus is likely to extend toward the stacked ring assembly (**Fig 4B**), potentially indicating a role for the N-terminus to localizing IRBIT_2_ to or securing IRBIT_2_ against the α_6_-dATP rings. A stoichiometry of (α_6_-dATP)_2_(IRBIT_2_)_3_ for the IRBIT-*Hs*RNR complex was unexpected but does explain the mass photometry data. With a molecular weight of 1440 kDa, a (α_6_-dATP)_2_(IRBIT_2_)_3_ complex matches the highest molecular weight peak in the mass photometry (**Fig2 D**). The other unaccounted molecular weight peak (∼1100 kDa) observed by mass photometry matches the molecular weight of the two stacked rings (1080 kDa).

**Figure 4.**
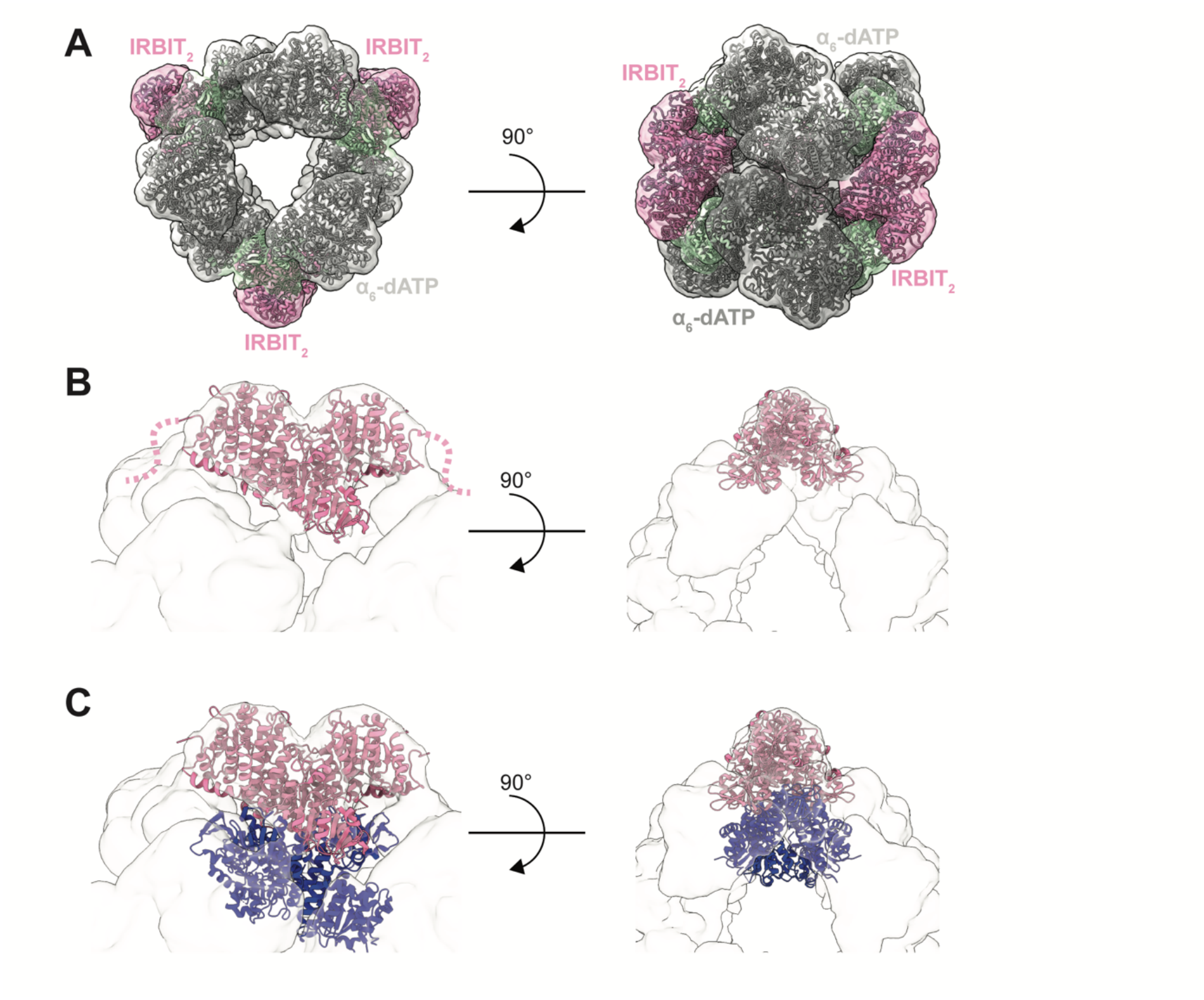
IRBIT bridges the stacked α_6_-dATP rings. **A.** IRBIT (PDB: 3MTG) fit into the density that is not accounted for by the stacked α_6_-dATP rings. **B.** The IRBIT dimer fits best into the density, as can be seen from both side and top-down views of the complex. In the side view, possible position for the N-terminal tails are shown in pink dashed lines. **C.** The IRBIT tetramer, which can be found as a crystal contact in the deposited crystal structure of IRBIT, crashes into the ring. The same interface on the IRBIT dimer which interacts with the stacked α_6_-dATP rings is the same interface that the IRBIT tetramer forms over.

### Translational ring motions seem to be coupled to the occupancy of IRBIT_2_

The observation that density for IRBIT_2_ only appears at low contour levels (**Fig 3F**) coupled with the observed peak at ∼1100 in the mass photometry (**Fig 2D**) suggests incomplete IRBIT_2_ occupancy of the stacked rings complex. To understand the heterogeneity in our dataset, we turned to cryoDRGN with the downstream implementation of **m**odel-based **a**nalysis of **v**olume **en**sembles (MAVEn) (49, 50). This analysis shows that IRBIT_2_ occupancy varied across the particle stack and was generally much lower than the occupancy of the two α_6_-dATP rings (**Fig 5A**). MAVEn analysis of occupancy showed that the three IRBIT sites had similar occupancy to each other (**Fig 5B**), a finding that could indicate cooperative IRBIT binding. The two α_6_-dATP rings also had similar occupancy (**Fig 5C**). Interestingly, if we separate particles stacks with low IRBIT occupancy, medium IRBIT occupancy, and high IRBIT occupancy and compare them, we find a correlation with IRBIT occupancy and the distance between the α_6_-dATP stacked rings (**Fig 5D**). The higher the IRBIT occupancy, the closer the rings (**Fig 5D** and **Movie S2**). From one end of the principal component to the other, the rings were brought together by ∼6 Å. These results suggest that IRBIT binding plays a role in compressing the rings together.

**Figure 5.**
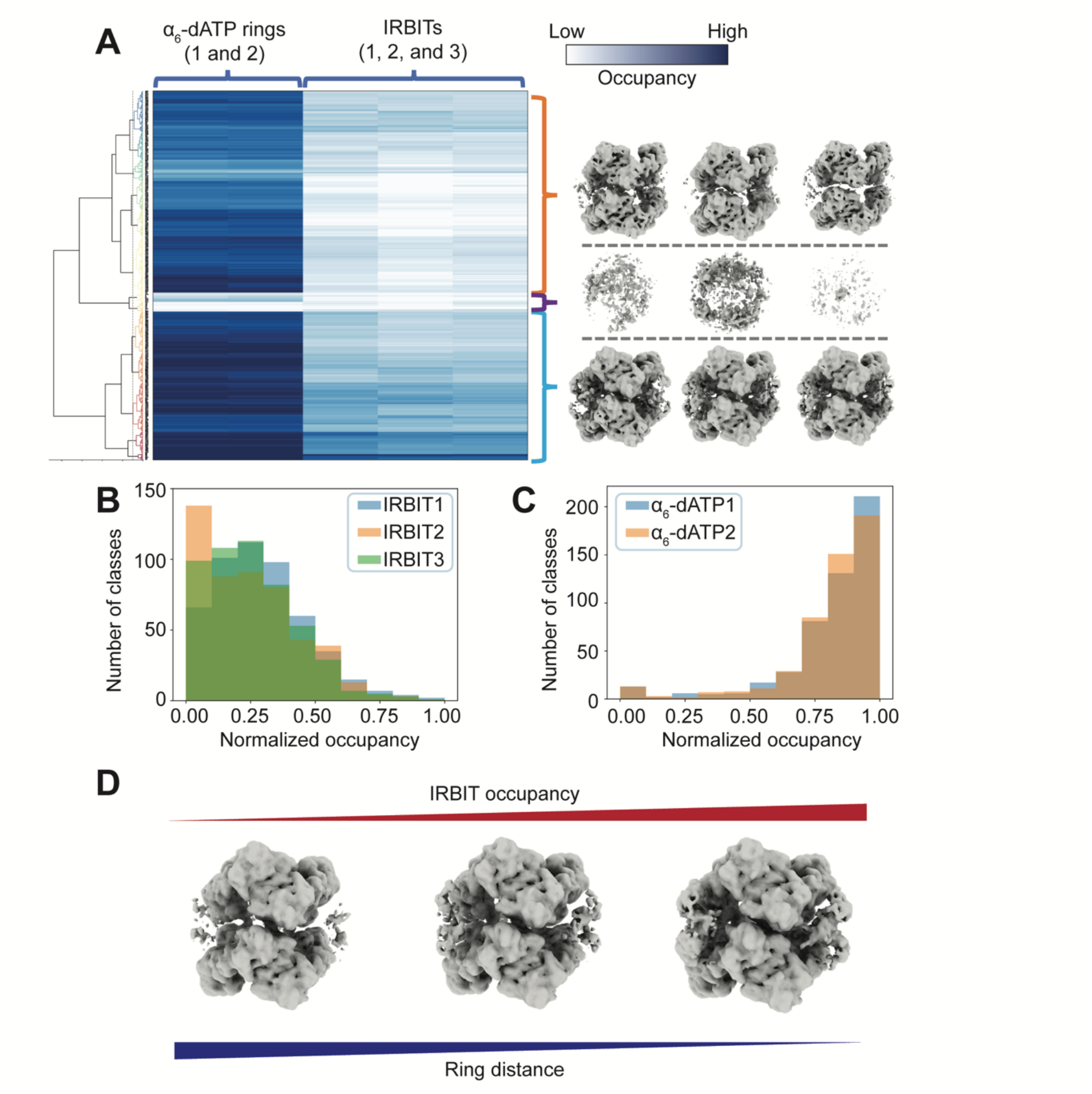
Heterogeneity of the IRBIT-HsRNR complex as analyzed by cryoDRGN. **A.** Heat map from MAVEn analysis of the particle stack suggests that there are differences in occupancy in IRBIT, but the α_6_-dATP rings are high in their occupancy across the particle stack. On the right of the heat map, representative volumes from each of the structural blocks are shown. **B.** MAVEn analysis of occupancy shows that the three IRBIT sites are similar in their occupancy **C.** MAVEn analysis of occupancy shows that the two α_6_-dATP rings are similar in their occupancies. **D.** Visualization of the cryoDRGN model along one of the principal components shows that as IRBIT occupancy increases, the rings get closer together.

### The IRBIT_2_ binding sites are at the cone domains

The particle stack with the highest IRBIT_2_ occupancy was used in the final map reconstruction (**Fig S5**). Docking of deposited structures (37) into the reconstruction shows that IRBIT_2_ bridges the gap between the two rings, specifically by binding at the α subunit’s cone domains (**Fig 6A**). This binding mode is facilitated by α_6_ rings stacking with their cone domains aligned; the three cone-cone domain interfaces of the top ring sit directly above the three cone-cone domain interfaces of the bottom ring. With rings arranged thusly, one IRBIT protomer of IRBIT dimer binds to a top ring cone-cone domain interface and the other protomer of the IRBIT dimer binds to a bottom ring cone-cone domain interface (**Fig 6B**). Three IRBIT_2_ are required, one IRBIT_2_ for each of the three cone-cone domain interfaces that connect the three α_2_ of the α_6_ ring **(Fig 6A**). Given that the cone domains are the allosteric regulatory sites, the direct binding of IRBIT to the cone domain provides a mechanism for the reported (44) sensing the presence of bound dATP. Rigid body refinement of the two α_6_ rings and the three IRBIT_2_ into the cryo-EM map shows the close juxtaposition of IRBIT to the cone-domain bound dATP molecules (**Fig 6C**).

**Figure 6.**
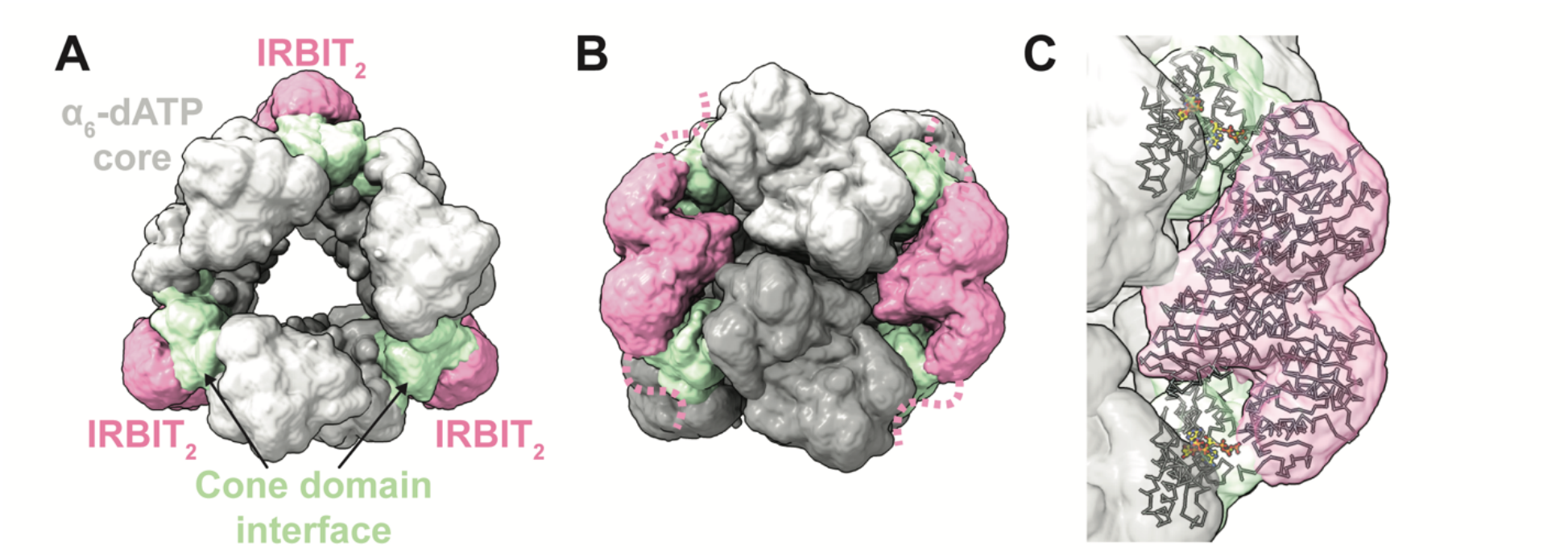
IRBIT binds to the dATP-cone domain of the α_6_-dATP ring. **A.** The (α_6_-dATP)_2_(IRBIT_2_)_3_ reconstruction colored by structural segments. The cone domains of the α_6_-dATP rings are in green, whereas the rest of the α_6_-dATP rings are gray and white. IRBIT_2_ density is in pink. **B.** Side view shows that one IRBIT promoter binds to the cone domain of a top ring while the other IRBIT promoter binds to the cone domain of the bottom ring. In this way, an IRBIT dimer brings the two rings together. The disordered N-terminus of IRBIT is shown in pink dashed lines. **C.** IRBIT_2_ and dATP cone domain interaction shown in C-alpha with dATP shown in ball-and-stick model (yellow sticks).

## Discussion

The proper regulation of RNR activity is paramount to cellular survival and the maintenance of cellular homeostasis. Many studies have focused on the role of dATP and ATP, which respectively act as the native inhibitor and activator of class Ia RNRs (3). In the case of eukaryotic RNRs, there are many additional layers of regulation, with one such layer coming from protein-based regulators (38, 41, 43). Much of the current understanding of this mode of regulation comes from studies of Sml1, a protein-based regulator of the *Sc*RNR system. However, Sml1 interacts with both ATP and dATP bound forms of *Sc*RNR, whereas IRBIT, the protein regulator of metazoans RNR, seems to only interact with *Hs*RNR in the presence of dATP (44, 47). Here, we used cryo-EM and mass photometry to show that the IRBIT-*Hs*RNR regulatory complex in humans is an (α_6_-dATP)_2_(IRBIT_2_)_3_ complex composed of two parallel α_6_-dATP rings that are joined together by three IRBIT_2_ oligomers interacting at the cone domains.

The (α_6_-dATP)_2_(IRBIT_2_)_3_ complex observed by cryo-EM is consistent with the mass photometry data. Prior to studying the complex using cryo-EM, we hypothesized that IRBIT bound to a single α_6_-dATP ring, giving theoretical masses of 900 kDa and 1260 kDa with the binding of either three IRBIT dimers or tetramers, respectively. However, what we observed did not match those predictions. The mass of the (α_6_-dATP)_2_(IRBIT_2_)_3_ complex we observed by cryo-EM is 1440 kDa, which matches the mass of the larger of the two observed peaks (∼1500 kDa). The smaller of the two observed peaks (∼1100 kDa) matches an (α_6_-dATP)_2_ stack with no IRBIT_2_ molecules bound (1080 kDa). However, in the absence of IRBIT, we never see (α_6_-dATP)_2_, suggesting that the IRBIT is required for the stacking of α_6_ rings. The 1100 kDa peak could therefore be a disassembly product. Following IRBIT_2_ departure, the stacked rings might be stable for a limited time, especially in the absence of ATP, allowing us to measure their mass. The fact that we have not observed a mass clearly consistent with (α_6_-dATP)_2_IRBIT_2_ or (α_6_-dATP)_2_(IRBIT_2_)_2_ raises the question of whether IRBIT_2_ binding is cooperative. Molecular logic suggests that the binding of one IRBIT_2_ dimer should position the rings close together and orient them so that their cone domains are aligned. This alignment should facilitate the binding of the second and third IRBIT_2_ molecules, making the binding cooperative. This question awaits further study. Also, given the observation that the N-terminus of IRBIT is sufficient for RNR binding, it would be interesting to know if the ∼100 residues of the IRBIT N-terminus are also sufficient for ring stacking (44).

We previously showed that IRBIT only binds to RNR when dATP is bound, and that IRBIT binding decreases the *k*_off_ for dATP from α (44). However, the molecular mechanism by which IRBIT senses a dATP-bound state and/or decreases *k*_off_ was unknown. Here we find that IRBIT binds directly to the cone domains of RNR, providing a mechanism to both sense the presence of dATP and decrease *k*_off_. A decreased *k*_off_ of dATP from the RNR cone domains is consistent with the fact that IRBIT buries the cone domains away from solvent. High ATP concentrations does cause IRBIT-RNR complex disassembly and enzyme reactivation (44), presumably by the displacement of dATP from the cone domains. However, the ability of ATP to displace dATP and cause ring disassembly would appear to be considerably harder with IRBIT positioned covering the cone domains (**Fig 6C**).

It is easy to understand why the IRBIT-RNR complex that we observe is inactive. Enzyme activity requires that the β_2_ subunits transfer a radical species to α_2_, and the β_2_ subunit cannot bind to α_2_ in a catalytically competent manner when α_2_ is part of a ring (**Fig 7A**). To be catalytically competent, β_2_ would have to be inside of the ring, and given that β_2_ is ∼80 Å wide and the inside of the ring is ∼60 Å wide, β_2_ cannot fit (**Fig 7A)**. Although rings do form in the presence of ATP, those rings have been shown to be unstable by small-angle X-ray scattering, breaking apart in the presence of β_2_ (33). A structure of the active state of human RNR has not been obtained but is thought to be an α_2_β_2_ complex, formed as the α_6_ rings disassemble in the presence of β_2_. Previous work showed that the p53-inducible human β_2_ subunit, p53R2 or RRM2B, co-fractionated with α_2_ and IRBIT in dATP-dependent complexes (44). We did not include β_2_ subunits in our reconstitutions, and whether β_2_ associates with the IRBIT-bound complex could be tested in future work. The formation of this (α_6_-dATP)_2_(IRBIT_2_)_3_ complex generates additional steps between inhibited and active states of RNR (**Fig 7A**), making it more arduous for the β_2_ subunit to access α_2_ in a catalytically competent manner. However, forming stacked rings purely for the purpose of keeping the β_2_ subunit from α_2_ seems unnecessarily complicated, raising the question of whether this complex has another function.

**Figure 7.**
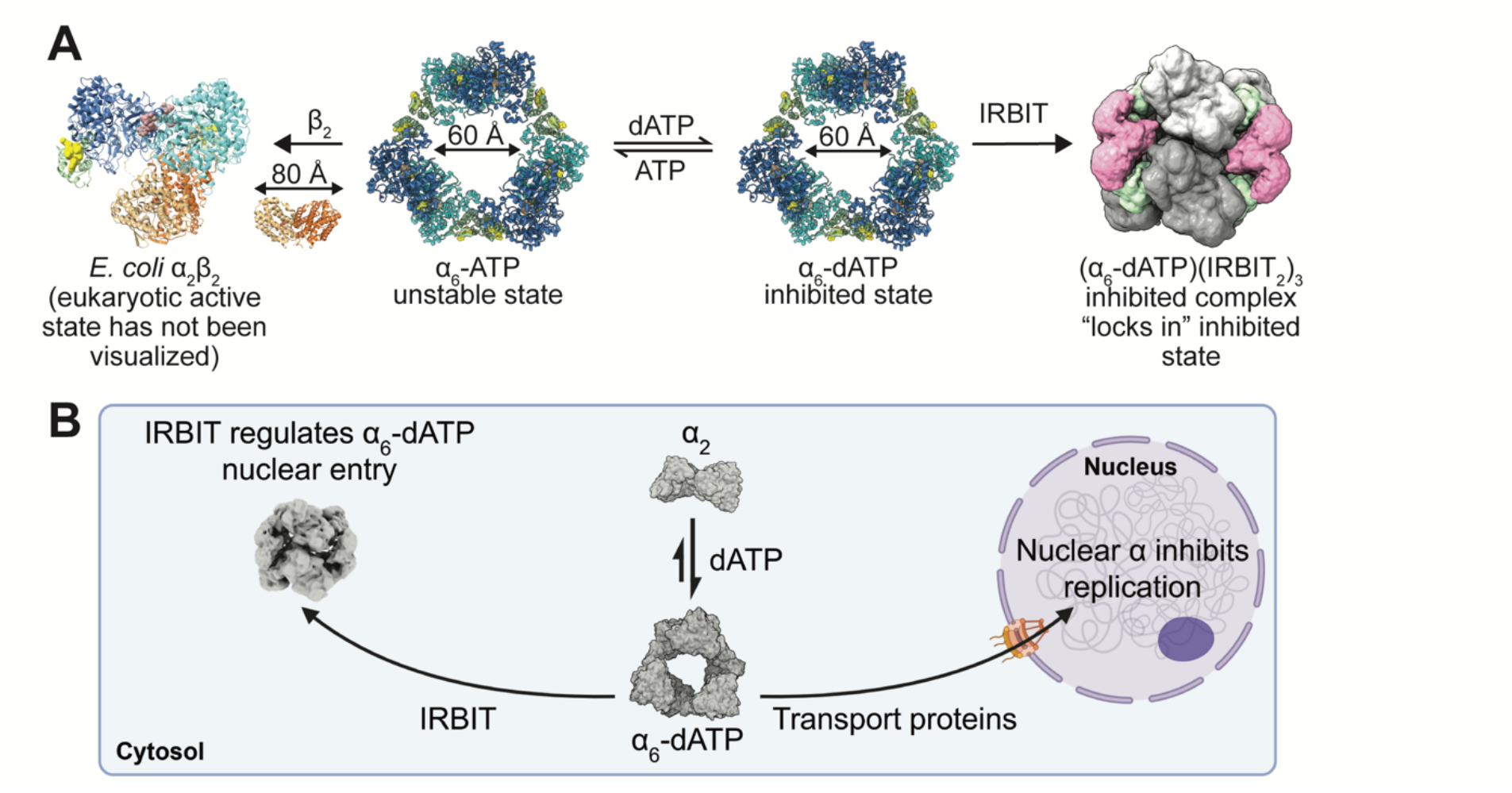
Complex formed between IRBIT and the α subunit of RNR enhances dATP inhibition of RNR activity and antagonizes RNR nuclear entry. **A.** Activity regulation of *Hs*RNR: left, a model for the active α_2_β_2_ state, with β_2_ positioned for radical transfer to α; left middle, α_6_ ring structure formed with ATP that is readily converted to active state; right middle, inactive α_6_-dATP ring structure that β_2_ cannot access; right, additionally inhibited (α_6_-dATP)_2_(IRBIT_2_)_3_ state. β_2_ access is even more limited when α is in a (α_6_-dATP)_2_(IRBIT_2_)_3_ and dissociation of dATP from the complex is hindered. **B.** IRBIT_2_ has been found to antagonize nuclear entry of α_6_-dATP rings. Our data offer a mechanism for this antagonization, by stacking (α_6_-dATP)_2_ rings together, the complex becomes too large for nuclear entry, keeping the α subunit of RNR in the cytosol.

It is possible that the (α_6_-dATP)_2_(IRBIT_2_)_3_ complex has a role in RNR cell biology that is completely independent of its enzymatic role in deoxyribonucleotide production. Work from the lab of Jim A. Wright found that overexpression of the mammalian α subunit can suppress malignancy both in cell lines and *in vivo* (51). The lab of Yimon Aye recently provided an explanation for this observation, showing α_6_ nuclear translocation in HeLa, K562, HEK-293T, OCI-LY3, COS-7, and mouse embryonic fibroblast cell lines, where it has an antiproliferative effect (52). In the nucleus, the α subunit interacts with the **z**inc-finger **RAN**-**b**inding domain containing **3** (ZRANB3) nuclear protein, inhibiting ZRANB3 from promoting DNA replication under both homeostatic conditions and during DNA damage (52). By inhibiting ZRANB3, the RNR α subunit is acting anti-proliferatively (52).

The nuclear translocation is a critical component of the antiproliferative effect of the tumor suppressing properties of the α subunit (52). Entry into the nucleus is gated by the nuclear pore complex (NPC), a molecular assembly of >100 MDa that allows molecules <∼40 kDa to bypass into the nucleus by diffusion, but an α_6_ ring is too large to enter via that mechanism (53). The entry of molecules >40 kDa is facilitated by karyopherin proteins, and the Aye group found that nuclear translocation of the α_6_ ring is mediated by the karyopherin importin-α1 (52). Additionally, IRBIT overexpression was found to antagonize nuclear entry, increasing the amount of the RNR α subunit that is present in the cytosol (52). This finding implies that IRBIT may be involved in regulating the cytosolic-to-nuclear ratio of the RNR α subunit. Our work shows that IRBIT sequesters α_6_-dATP into an (α_6_-dATP)_2_(IRBIT_2_)_3_ complex, suggesting that this is the state that traps the RNR α subunit in the cytosol (**Fig 7B**). We speculate that by stacking two α_6_-dATP rings together, IRBIT create a complex that is incompatible with nuclear transport by importin-α1. The recent work from the Aye lab also finds that the nuclear entry promoted by ClF treatment is halted by IRBIT overexpression, suggesting that the α_6_-ClFTP is also trapped by the formation of a complex similar to our observed (α_6_-dATP)_2_(IRBIT_2_)_3_ complex (52).

In summary, the RNR-IRBIT structure that we have obtained here was unexpected. No one predicted that two α_6_-dATP rings would be brought together via IRBIT-cone domain interactions, generating a giant 1440 kDa complex. However, the IRBIT-cone domain interactions explain two very important features of RNR-IRBIT interactions: how dATP binding is sensed by IRBIT and how it is regulated by IRBIT. The architecture of the IRBIT-*Hs*RNR complex also explains IRBIT’s regulatory function in enhancing dATP inhibition of RNR’s catalytic activity; the β_2_ subunit cannot access α_2_ for radical transfer with α_2_ is sequestered within stacked α_6_ rings. The architecture further explains IRBIT’s ability to keep α in the cytosol; IRBIT binding more than doubles the size of the complex. Importantly, when RNR is catalytically active, it is generating dNTPs for cell division, i.e. having a proliferative effect on the cell. On the other hand, when the RNR α subunit is in the nucleus bound to ZRANB3, α has an antiproliferative effect on the cell. Incredibly, IRBIT appears to regulate both of these contrary cellular effects of RNR. The more we study RNR, the more complexity we discover and the more we realize that understanding RNR regulation is critical to our understanding of cell proliferation.

## Materials and Methods

Materials, bacmid generation, and protein expression and purification are described in the *SI Appendix, Materials and Methods*.

Methods for the preparation of the negative stain samples, mass photometry, and rigid body fitting are described in the *SI Appendix, Materials and Methods*.

### Cryo-EM sample preparation

Blotting and plunge freezing were done using a ThermoFischer Scientific Vitrobot (Mk IV) cryo-plunger in the Cryo-EM Facility at MIT.nano. The blotting chamber set to a relative humidity of 95% and a temperature of 4 °C; blotting paper used was Electron Microscopy Sciences Vitrobot Filter Paper, Grade 595, 50 mm outer diameter and 20 mm inner diameter. The preparation of the α_6_-dATP:IRBIT complex for cryogenic electron microscopy (cryo-EM) was similar to the preparation of the complex for mass photometry and negative stain EM (*SI appendix, Materials and Methods*). A 10 μL α_6_-dATP **cryo-EM ring mix** composed of 20 – 25 μM α subunit, 100 μM dATP, and 1 mM CDP in 1X MP-EM buffer (50 mM HEPES [pH 7.6], 100 mM KCl, 15 mM MgCl_2_, 2.5% v/v glycerol) was incubated at 37 °C for 10 min. Then, a 10 μL **cryo-EM complex mix** composed of 100 μM dATP, 1 mM CDP, and 6 μM α subunit with 6 μM IRBIT was made in MP-EM buffer and was incubated at RT for 10 min, using the **cryo-EM ring mix** as the source of the α subunit. Quantifoil R1.2/1.3 Cu 300 Mesh holey-carbon grids were glow discharged at −15 mA for 60s and immediately used for plunging. An aliquot (3 μL) of the **cryo-EM complex mix** was applied to a freshly glow discharged grids, and a blot force of 5 and a blot time of 5 s was used for blotting prior to vitrification in liquid ethane (**Table S1**).

### Cryo-EM data collection

Data (both screening images and datasets) were collected at the Cryo-EM Facility at MIT.nano. Cryo-EM grid screening was done using a ThermoFischer Scientific Talos Arctica G2 operated at an acceleration voltage of 200 kV with a Falcon 3EC camera and a defocus of −2 mm.The dataset was collected on a ThermoFischer Scientific Titan Krios G3i operated at 300 kV with a K3 direct electron detector (Gatan) with a GIF energy filter (Gatan) operated at a slit width of 20 eV. The objective lens spherical aberration was 2.7 mm. Automated data acquisition was carried out using FEI EPU software at a nominal magnification of 130,000X, corresponding to a pixel size of 0.654 Å per pixel (super-resolution bin by 2). Image stacks of 50 fractions were collected in counting mode over 1.26 s. The total exposure was 52.46 e^-^/Å^2^. Defocus values between −0.03 and −2.0 μm were used. The dataset was composed of 8,257 exposures. The data collection parameters are summarized in **Table S1**.

### Data processing

Cryo-EM data processing of the 1:1 α:IRBIT dataset (Table II.1) was carried out using a combination of CryoSPARC v3.3.2 (54), UCSF pyem v0.5 (55), RELION 4.0-beta (56), and cryoDRGN v0.3.4 (49, 50). The following pre-processing and initial volume section done in CryoSPARC is summarized in **Fig S4**. Frames and dose-fractionated exposures were aligned and summed using Patch Motion Correction in CryoSPARC. Contrast transfer function parameters were estimated using CryoSPARC’s implementation of CTFFIND4. Motion corrected, CTF estimated micrographs were then used to manually pick 777 particles, and then 752 particles were extracted from those micrographs with a box size of 540 pix. 2D classification was carried out on those particles with 10 classes. The best classes were used in a template picker, using a particle diameter of 230 Å, a 10 Å lowpass filter applied to micrographs, and a minimum separation between particles of 1 diameter to pick particles from 8,257 micrographs. 666,048 particles were extracted at a box size of 540 pixels (pixel size of 0.654 Å/pix), and 2D classification with 50 classes carried out. The best classes, containing 282,580 particles, were used to generate an *Ab-initio* model with no imposed symmetry. The particles were subjected to homogeneous refinement, and the refined model was used to create 50 2D templates. These templates were used in a template picker, with identical parameters to the previous template picker from 8,257 micrographs. 549,368 particles were picked from 8257 micrographs, and particles were extracted (box size 750 x 750 pixels, Fourier cropped to 384 x 384 pixels). Particles were subjected to 2D classification, and 211,068 particles were used to generate an *Ab initio* volume with no imposed symmetry. These particles were subjected to homogeneous refinement. Particles from the homogeneous refinement were then transferred to RELION 4.0-beta; a .star file (compatible with Relion) was made from a .csparc file (outputs of CryoSPARC jobs) from the final homogeneous refinement carried out in cryoSPARC using the UCSF pyEM program suite. The remainder of the processing for this dataset is summarized in **Fig S5**. In RELION, particles were subjected to 3D classification with six classes, and the particles from the best classes (119,422 particles) were selected to move forward to 3D autorefine with no imposed symmetry. To prepare for cryoDRGN processing, the poses and CTF parameters from the 3D autorefine job were converted to a format compatible with cryoDRGN, and the particles were downsampled to a box size of 128 pixels. Upon confirming the model had converged, the 49^th^ epoch of the model was analyzed using cryoDRGN analyze. *k*-means clustering was used to generate 20 volumes that were visualized in ChimeraX, from which “junk” classes were manually determined. Particles were filtered to 97,778 based on *k*-means clustering, and those particles were subjected to 3D autorefine. Using the outputs of this 3D autorefine, CTF and pose parameters were converted to a format compatible with cryoDRGN, and then particles downsampled to 128 pixels (pixel size of 3.84 Å/pix) were used to train a cryoDRGN model. *k*-means clustering was used to generate 50 volumes, and the best volume was chosen based on the best occupancy. Atomic models of two α_6_-dATP (PDB: 6AUI) and three IRBIT_2_ (PDB: 3MTG) were docked into the volume using ChimeraX. **M**odel-based **A**nalysis of **V**olume **En**sembles (MAVEn)(57) scripts were used to generate volumes from the docked atomic models, from which masks for the subunits were generated. Masks were used to perform occupancy analysis using the MAVEn scripts on *k*-means 500 volumes from the cryoDRGN model. The same masks were used to perform per-particle analyses of subunit occupancy. Both MAVEn and per-particle occupancy analyses showed that there were differences in the occupancy of IRBIT across the particle stack. A final stack composed of 29,367 particles particles with the highest IRBIT occupancy (according to per-particle analysis of subunit occupancy) was subjected to 3D autorefine with D3 symmetry to obtain a final reconstruction at 4.72-Å resolution (FSC=0.143). Local resolution was estimated in RELION, and the 3D FSC plots were generated by the Remote 3DFSC Processing Server (Salk Institute); the FSC curves, local resolution, and angular distribution of the final reconstruction can be found in **Fig S6**. Details from the final reconstruction of the complex are summarized in **Table S1**.

## Data, Materials, and Software Availability

Coordinates and EM data have been deposited in the protein data bank (PDBID: XXXX), the electron microscopy data bank (EMDB) (EMD-XXXXX), and the electron microscopy public image archive (EMPIARs) (EMPIAR-XXXXX). All other data are included in the manuscript and/or the SI appendix.

## Acknowledgements

We would like to thank Seychelle M. Vos for providing DH10α EMbacY cells for bacmid generation and thank the Vos lab for advice on protein expression. We would also like to thank Davis lab (MIT) members’ Barrett M. Powell and Laurel F. Kinman for help with MAVEn and cryoDRGN analysis. This work was supported by National Institutes of Health (NIH) Grant R35GM126982 (to C.L.D); NIH Grant T32 GM007287 (to G.P.G.); NIH grant F31 GM146448 (to G.P.G.); NIH grant F32 GM143840 (K.M.B.). A.A. and M.D. were supported by the Intramural Research Program of the Eunice Kennedy Shriver National Institute of Child Health and Human Development at the National Institutes of Health, USA (Intramural Project #Z01 HD008954). C.L.D. is an HHMI Investigator. The Biophysical Instrumentation Facility for the Study of Complex Macromolecular Systems (NSF-0070319) is gratefully acknowledged. Negative Stain EM samples were imaged at the Brandeis Electron Microscopy Facility. Cryo-EM specimens were prepared and imaged at the Department of Biology Cryo-EM Facility in MIT.nano. Cryo-EM specimens were screened on a Talos Arctica microscope, which was a gift from the Arnold and Mabel Beckman Foundation.

## References

1. C. K. Mathews, Deoxyribonucleotide metabolism, mutagenesis and cancer. Nat. Rev. Cancer 15, 528–539 (2015).

2. D. Hanahan, R. A. Weinberg, Hallmarks of Cancer: The Next Generation. Cell 144, 646–674 (2011).

3. B. L. Greene et al., Ribonucleotide Reductases: Structure, Chemistry, and Metabolism Suggest New Therapeutic Targets. Annu. Rev. Biochem. 89, 45–75 (2020).

4. G. Weinberg, B. Ullman, D. W. Martin, Mutator phenotypes in mammalian cell mutants with distinct biochemical defects and abnormal deoxyribonucleoside triphosphate pools. Proc. Natl. Acad. Sci. U. S. A. 78, 2447–2451 (1981).

5. A. A. Burnim, M. A. Spence, D. Xu, C. J. Jackson, N. Ando, Comprehensive phylogenetic analysis of the ribonucleotide reductase family reveals an ancestral clade. eLife 11, e79790 (2022).

6. P. Nordlund, B. M. Sjöberg, H. Eklund, Three-dimensional structure of the free radical protein of ribonucleotide reductase. Nature 345, 593–598 (1990).

7. U. Uhlin, H. Eklund, Structure of ribonucleotide reductase protein R1. Nature 370, 533–539 (1994).

8. S. Licht, G. J. Gerfen, J. Stubbe, Thiyl radicals in ribonucleotide reductases. Science 271, 477–481 (1996).

9. B. M. Sjöberg, P. Reichard, A. Gräslund, A. Ehrenberg, The tyrosine free radical in ribonucleotide reductase from *Escherichia coli*. J. Biol. Chem. 253, 6863–6865 (1978).

10. M. Bennati et al., EPR distance measurements support a model for long-range radical initiation in *E. coli* ribonucleotide reductase. J. Am. Chem. Soc. 127, 15014–15015 (2005).

11. M. R. Seyedsayamdost, C. T. Chan, V. Mugnaini, J. Stubbe, M. Bennati, PELDOR spectroscopy with DOPA-β2 and NH_2_Y-α2s: distance measurements between residues involved in the radical propagation pathway of *E. coli* ribonucleotide reductase. J. Am. Chem. Soc. 129, 15748– 15749 (2007).

12. E. C. Minnihan et al., Generation of a stable, aminotyrosyl radical-induced α2β2 complex of *Escherichia coli* class Ia ribonucleotide reductase. Proc. Natl. Acad. Sci. U. S. A. 110, 3835–3840 (2013).

13. U. von Döbeln, P. Reichard, Binding of Substrates to *Escherichia coli* Ribonucleotide Reductase. J. Biol. Chem. 251, 3616–3623 (1976).

14. N. C. Brown, P. Reichard, Role of Effector Binding in Allosteric Control of Ribonucleoside Diphosphate Reductase. J. Mol. Biol. 46, 39–55 (1969).

15. M. Eriksson et al., Binding of allosteric effectors to ribonucleotide reductase protein R1: Reduction of active-site cysteines promotes substrate binding. Structure 5, 1077–1092 (1997).

16. C. M. Zimanyi, P. Y. Chen, G. Kang, M. A. Funk, C. L. Drennan, Molecular basis for allosteric specificity regulation in class Ia ribonucleotide reductase from *Escherichia coli*. eLife 5, e07141 (2016).

17. A. Larsson, P. Reichard, Enzymatic synthesis of deoxyribonucleotides. IX. Allosteric effects in the reduction of pyrimidine ribonucleotides by the ribonucleoside diphosphate reductase system of Escherichia coli. J. Biol. Chem. 241, 2533–2539 (1966).

18. A. Larsson, P. Reichard, Enzymatic synthesis of deoxyribonucleotides. X. Reduction of purine ribonucleotides; allosteric behavior and substrate specificity of the enzyme system from Escherichia coli B. J. Biol. Chem. 241, 2540–2549 (1966).

19. C. K. Mathews, DNA precursor metabolism and genomic stability. FASEB J. 20, 1300–1314 (2006).

20. T. T. Schmidt et al., A genetic screen pinpoints ribonucleotide reductase residues that sustain dNTP homeostasis and specifies a highly mutagenic type of dNTP imbalance. Nucleic Acids Res. 47, 237–252 (2019).

21. D. Ahluwalia, R. J. Bienstock, R. M. Schaaper, Novel mutator mutants of *E. coli* nrdAB ribonucleotide reductase: Insight into allosteric regulation and control of mutation rates. DNA Repair (Amst.) 11, 480–487 (2012).

22. L. J. Wheeler, I. Rajagopal, C. K. Mathews, Stimulation of mutagenesis by proportional deoxyribonucleoside triphosphate accumulation in *Escherichia coli*. DNA Repair 4, 1450–1456 (2005).

23. B. A. Kunz et al., International Commission for Protection Against Environmental Mutagens and Carcinogens. Deoxyribonucleoside triphosphate levels: a critical factor in the maintenance of genetic stability. Mutat. Res. 318, 1–64 (1994).

24. S. Gon, R. Napolitano, W. Rocha, S. Coulon, R. P. Fuchs, Increase in dNTP pool size during the DNA damage response plays a key role in spontaneous and induced-mutagenesis in *Escherichia coli*. Proc. Natl. Acad. Sci. U. S. A. 108, 19311–19316 (2011).

25. R. Rofougaran, M. Crona, M. Vodnala, B. M. Sjöberg, A. Hofer, Oligomerization status directs overall activity regulation of the *Escherichia coli* class Ia ribonucleotide reductase. J. Biol. Chem. 283, 35310–35318 (2008).

26. N. Ando et al., Structural interconversions modulate activity of *Escherichia coli* ribonucleotide reductase. Proc. Natl. Acad. Sci. U. S. A. 108, 21046–21051 (2011).

27. G. Kang, A. T. Taguchi, J. Stubbe, C. L. Drennan, Structure of a trapped radical transfer pathway within a ribonucleotide reductase holocomplex. Science 368, 424–427 (2020).

28. C. M. Zimanyi et al., Tangled up in knots: Structures of inactivated forms of *E. coli* class Ia ribonucleotide reductase. Structure 20, 1374–1383 (2012).

29. M. A. Funk, C. M. Zimanyi, G. A. Andree, A. E. Hamilos, C. L. Drennan, How ATP and dATP act as molecular switches to regulate enzymatic activity in the prototypical bacterial class Ia ribonucleotide reductase. Biochemistry 63, 2517–2531 (2024).

30. P. Y.-t. Chen, M. A. Funk, E. J. Brignole, C. L. Drennan, Disruption of an oligomeric interface prevents allosteric inhibition of *Escherichia coli* class Ia ribonucleotide reductase. J. Biol. Chem. 293, 10404–10412 (2018).

31. J. Narasimhan et al., Ribonucleotide reductase, a novel drug target for gonorrhea. eLife 11, e67447 (2022).

32. R. Rofougaran, M. Vodnala, A. Hofer, Enzymatically active mammalian ribonucleotide reductase exists primarily as an α6β2 octamer. J. Biol. Chem. 281, 27705–27711 (2006).

33. N. Ando et al., Allosteric Inhibition of Human Ribonucleotide Reductase by dATP Enables the Stabilization of a Hexamer. Biochemistry 55, 373–381 (2016).

34. Y. Aye, J. Stubbe, Clofarabine 5’-di and -triphosphates inhibit human ribonucleotide reductase by altering the quaternary structure of its large subunit. Proc. Natl. Acad. Sci. U. S. A. 108, 9815–9820 (2011).

35. J. Wang, G. J. S. Lohman, J. Stubbe, Mechanism of inactivation of human ribonucleotide reductase with p53R2 by gemcitabine 5′-diphosphate. Biochemistry 48, 11612–11621 (2009).

36. J. W. Fairman et al., Structural basis for allosteric regulation of human ribonucleotide reductase by nucleotide-induced oligomerization. Nat. Struct. Mol. Bio. 18, 316–322 (2011).

37. E. J. Brignole et al., 3.3-Å resolution cryo-EM structure of human ribonucleotide reductase with substrate and allosteric regulators bound. eLife 7, e31502 (2018).

38. X. Zhao, E. G. D. Muller, R. Rothstein, A Suppressor of Two Essential Checkpoint Genes Identifies a Novel Protein that Negatively Affects dNTP Pools. Mol. Cell 2, 329–340 (1998).

39. C. Liu et al., Cop9/signalosome subunits and Pcu4 regulate ribonucleotide reductase by both checkpoint-dependent and -independent mechanisms. Genes Dev. 17, 1130–1140 (2003).

40. X. Zhao et al., Mutational and structural analyses of the ribonucleotide reductase inhibitor Sml1 define its Rnr1 interaction domain whose inactivation allows suppression of mec1 and rad53 lethality. Mol. Cell. Biol. 20, 9076–9083 (2003).

41. A. Chabes, V. Domkin, L. Thelander, Yeast Sml1, a Protein Inhibitor of Ribonucleotide Reductase. J. Biol. Chem. 274, 36679–36683 (1999).

42. Z. Zhang, K. Yang, C. C. Chen, J. Feser, M. Huang, Role of the C terminus of the ribonucleotide reductase large subunit in enzyme regeneration and its inhibition by Sml1. Proc. Natl. Acad. Sci. U. S. A. 104, 2217–2222 (2007).

43. X. Zhao, A. Chabes, V. Domkin, L. Thelander, R. Rothstein, The ribonucleotide reductase inhibitor Sml1 is a new target of the Mec1/Rad53 kinase cascade during growth and in response to DNA damage. EMBO J. 20, 3544–3553 (2001).

44. A. Arnaoutov, M. Dasso, IRBIT is a novel regulator of ribonucleotide reductase in higher eukaryotes. Science 345, 1512–1515 (2014).

45. H. Ando, A. Mizutani, T. Matsu-ura, K. Mikoshiba, IRBIT, a Novel Inositol 1,4,5-Triphosphate (IP3) Receptor-binding Protein, Is Released from the IP3 Receptor upon IP3 Binding to the Receptor. J. Biol. Chem. 278, 10602–10612 (2003).

46. A. Arnaoutov et al., IRBIT Directs Differentiation of Intestinal Stem Cell Progeny to Maintain Tissue Homeostasis. iScience 23, 100954 (2020).

47. T. A. Misko et al., Inhibition of yeast ribonucleotide reductase by Sml1 depends on the allosteric state of the enzyme. FEBS Let. 590, 1704–1712 (2016).

48. T. Gomi et al., Cloning, bacterial expression, and unique structure of adenosylhomocysteine hydrolase-like protein 1, or inositol 1,4,5-triphosphate receptor-binding protein from mouse kidney. Biochim. Biophys. Acta 1784, 1786–1794 (2008).

49. E. D. Zhong, T. Bepler, B. Berger, J. H. Davis, CryoDRGN: reconstruction of heterogeneous cryo-EM structures using neural networks. Nat. Methods 18, 176–185 (2021).

50. L. F. Kinman, B. M. Powell, E. D. Zhong, B. Berger, J. H. Davis, Uncovering structural ensembles from single-particle cryo-EM data using cryoDRGN. Nat. Protoc. 18, 319–339 (2022).

51. H. Fan, A. Huang, C. Villegas, J. A. Wright, The R1 component of mammalian ribonucleotide reductase has malignancy-suppressing activity as demonstrated by gene transfer experiments. Proc. Natl. Acad. Sci. U. S. A. 94, 13181–13186 (1997).

52. Y. Fu et al., Nuclear RNR-α antagonizes cell proliferation by directly inhibiting ZRANB3. Nat. Chem. Biol. 14, 943–954 (2018).

53. K. E. Knockenhauer, T. U. Schwartz, The Nuclear Pore Complex as a Flexible and Dynamic Gate. Cell 164, 1162–1171 (2016).

54. A. Punjani, J. L. Rubinstein, D. J. Fleet, M. A. Brubaker, cryoSPARC: algorithms for rapid unsupervised cryo-EM structure determination. Nat. Methods 14, 290–296 (2017).

55. D. Asarnow, et al., UCSF pyem v0.5. Zeonodo. 10.5281/zenodo.3576630. Deposited 16 Dec 2019.

56. S. H. Scheres, RELION: implementation of a Bayesian approach to cryo-EM structure determination. J. Struct. Biol. 180, 519–530 (2012).

57. J. Sun, L. F. Kinman, D. Jahagirdar, J. Ortega, J. H. Davis, KsgA facilitates ribosomal small subunit maturation by proofreading a key structural lesion. Nat. Struct. Mol. Bio. 30, 1468–1480 (2023).

