## Supporting Information for "Molecular Basis of Activity Regulation of Human Ribonucleotide Reductase by a Protein-based Regulator"

PNAS

*To whom correspondence may be addressed
**Email:** cdrennan@mit.edu (C.L.D.)


**This PDF file includes:**

Supporting materials and methods
Figures S1 to S5
Tables S1
Legends for Movies S1 to S2
SI References

**Other supporting materials for this manuscript include the following:**

Movies S1 to S2

### Supplementary Materials and Methods

#### *Materials*

All chemicals, solvents, and reagents were purchased from Sigma-Aldrich unless otherwise noted below. All reagents were dissolved in water unless otherwise noted below. Potassium chloride and sodium chloride were purchased from Fisher Chemical. Constructs used for protein expression were all verified via sanger sequencing or whole-plasmid sequencing carried out by Quintara Biosciences or Plasmidsaurus, respectively. Q5® Site-Directed Mutagenesis Kit, Q5® 2X MasterMix, Monarch® PCR & DNA Cleanup Kit, Gibson Assembly® Cloning Kit, NEB® 5-alpha Competent E. coli (High Efficiency), and Color Prestained Protein Standard (Broad Range, 10 – 250 kDa) were purchased from New England Biolabs. Kanamycin (Kan) sulfate was purchased from GoldBio and used at a concentration of 50 µg/mL. Carbenicillin (Cbn) was purchased from GoldBio and used at a concentration of 100 µg/mL. Tetracycline (Tet), dissolved in 100% ethanol, was used at a concentration of 10 µg/mL. Gentamycin (Gent), dissolved in 100% ethanol, was purchased from GoldBio and used at a concentration of 10 µg/mL. X-gal, dissolved in 100% DMSO, was purchased from Roche and used at a concentration of 50 µg/mL. A 100X insect purification protease inhibitor mix was created in 100% ethanol with leupeptin, pepstatin A, PMSF, and benzamidine at concentrations of 28.4 mg/mL, 137 mg/mL, 17 mg/mL, and 0.33 mg/mL, respectively, and stored at -20 ºC until needed. Protein purification was carried out on an NGC Medium-Pressure Liquid Chromatography System (Biorad) or a MINIPLUS® 3 peristaltic pump (Gilson). TALON® resin was purchased from Takara Bio USA. All columns used were purchased from Cytiva Life Sciences. Ready-to-use uncoated slides and sample well cassettes used in mass photometry assays were purchased from Refeyn Ltd. NativeMarkTM Unstained Protein Standard were purchased from Thermo Fischer. Beta amylose and thyroglobulin standards for mass photometry were purchased as part of a Gel Filtration Markers Kit sold by Sigma Aldrich (MWGF1000-1KT). Powders were dissolved into 1X PBS + 5% v/v glycerol to obtain concentrated stocks of 15 µM thyroglobulin monomer and 100 µM β-amylose monomer, which were aliquoted, flash frozen and stored at -80 ºC. Stock solutions of any nucleotides used were made by dissolving powder in 50 mM HEPES and then adjusting to pH 7 using 2 M NaOH. The concentration of the stocks was determined by UV-vis spectroscopy using a Thermo ScientificTM NanoDropTM 2000/2000c Spectrophotometer with the following wavelengths and molar extinction coefficients: CDP – absorbance at 280 nm, $\varepsilon_{280}$ of $13.0*10^3\ M^{-1}\ cm^{-1}$; dATP – absorbance at 259 nm, $\varepsilon_{259}$ of $15.2*10^3\ M^{-1}\ cm^{-1}$.

#### *Bacmid generation, and protein expression in insect cells*

pFastBac HT vectors containing full-length cDNA for wild-type human $\alpha_2$ subunit (termed $His_6$-TEV-$\alpha_2$ below) were kindly provided by the Dasso lab. A bacmid containing the full-length cDNA for wild-type human IRBIT gene was kindly provided by the Dasso lab. The human IRBIT cDNA was PCR amplified from the bacmid containing human IRBIT using primers that bind to the SV40 polyA and *polh* promoter sequences found on the bacmid. The human IRBIT WT insert and the 438-A vector (a kind gift from Scott Gradia, Addgene plasmid [55218]) were then PCR amplified to prepare for Gibson Assembly (NEB) to generate the $His_6$-TEV-IRBIT construct below.

Purified plasmid DNA (0.25 – 1 µg) was electroporated into electrocompetent DH10 EMbacY (Geneva Biotech) *E. coli* to generate bacmids. Electroporated cells were grown for 3 – 4 h after electroporation to allow for transposase activity, and a small aliquot of the culture was diluted 1:5 into fresh LB, and was immediately plated on LB-agar plates containing Gent, IPTG, and X-gal. Blue-white colonies were resolved after ~14 – 24 h of growth at 37 °C. Bacmids were isolated from positive, white clones by isopropanol precipitation. Concentration bacmids were not measured, and instead we moved forward with samples where the precipitated DNA had formed a visible pellet.

Bacmids pellets were stored in 70% ethanol at -20 °C or transfected immediately into Sf9 cells grown in ESF 921™ media (Expression Systems). Bacmids pellets were solubilized in ~20-30 µL of sterile water. A transfection mixture composed of 3 µL of bacmid and 100 µL of Transfection Medium (Expression Systems) was incubated at RT for five minutes. Then, 100 µL of transfection reagent master mix (100 µL of Transfection Medium + 6 µL of X-tremeGENE™ 9 DNA Transfection Reagent [Roche]) was added to the transfection mixture and incubated for 30 min at RT. Finally, another 800 µL of transfection medium was added to the transfection mixture, and the entire mixture was added to adherent Sf9 cells at a density of $1*10^6$ cells/mL to generate $V_0$ virus. Cell density was measured using the Cell Counter CASY (Omni Life Science). Cells were grown at 27 °C for 24 h, and 2 mL of ESF921 media (Expression Systems) were added to the transfected cells. $V_0$ virus was harvested 48 – 96 h post transfection by collecting the media above transfected cells. The viral titer of the $V_0$ virus was not measured.

$V_1$ virus was generated by infecting a 25 mL culture of suspension Sf21 (or Sf9) cells at a density of $1*10^6$ cells/mL with ~100-300 µL of $V_0$ virus. Cells were grown at 27 °C with shaking at 100 rpm. Cell density was measured using the Cell Counter CASY (Omni Life Science) and were split daily to $1*10^6$ cells/mL. $V_1$ virus, and cells, were harvested 24 – 48 h after proliferation arrest. V1 virus was stored at 4 °C, and cells were flash frozen in $LN_2$ and stored at -80 °C. The viral titer of the $V_1$ virus was not measured.

To ensure that viruses were inducing high levels of expression of the hexahistidine tagged protein in the insect cells, a small-scale purification was carried out using TALON® resin. Any centrifugation steps, unless otherwise stated, are at 4000 x *g* for 1 min. Pellets were resuspended in 1 mL pull-down TALON® buffer (50 mM HEPES [pH 7.7], 300 mM NaCl, 10 mM imidazole, 10% v/v glycerol, 5 mM BME, and 1X insect purification protease inhibitor mix), disrupted by sonication (Branson Digital Sonifier, using a microtip, 10% amplitude, 10 s three times), clarified by 30 min of centrifugation at 20,000 x *g*, and then applied to 250 µL of TALON® resin equilibrated in pull-down TALON® buffer. The lysate + resin mixture was incubated at 4 °C with nutating, for 20 min, and then was centrifuged to allow for removal of the unbound fraction. The resin was then washed with 4 CV of pull-down TALON® buffer, incubated for 1 min at RT or 4 °C, and then centrifuged to sediment resin and remove wash buffer; this was repeated twice more (12 CV of total wash). $His_6$-tagged protein was eluted from the resin by application of 50 µL of TALON® elution buffer (50 mM HEPES [pH 7.6], 300 mM NaCl, 125 mM imidazole, 10% v/v glycerol, 5 mM BME), incubation at RT for 1 min, and then centrifuged to sediment resin and remove protein elution. Samples made from fractions from each step of the pull-down were run on an SDS-PAGE gel to assess protein expression.

$V_1$ viruses were used for large scale protein expression, where 300 – 1200 mL of Hi5 cells at a density of $1*10^6$ cells/mL were infected with 100 µL – 1 mL of $V_1$ virus. Cells were grown at 27 °C with shaking at 100 rpm. Cells were harvested 48 – 72 h post infection via centrifugation at 238 x *g* for 30 min. The media was decanted, and cell pellets were solubilized in cold ~20 – 40 mL of insect lysis buffer (50 mM HEPES [pH 7.7], 300 mM NaCl, 30 mM imidazole, 10% v/v glycerol, 5 mM BME, and 1X insect purification protease inhibitor mix). Cell slurries were snap-frozen in LN2 and then stored at -80 °C until purification. In our hands, expression for longer than 72 h did not help expression of any proteins used in this study.

##### *Protein purification of $His_6$-TEV-$α_2$ and $His_6$-TEV-$IRBIT^{WT}$ proteins expressed in Hi5 cells*

All steps were carried out at 4 °C. This purification protocol was inspired by those detailed in Vos *et al.*, *eLife* 2016. The frozen Hi5 cell slurry was thawed in a RT water bath. Thawing was expedited by the addition of 40 – 60 mL of RT insect lysis buffer. Upon thawing, cells were lysed via sonication (Branson Digital Sonifier, 35% amplitude, 1 s on, 3 s off for 3:30 min). Lysate was clarified by centrifugation at 28,000 x *g* for 1 h in an Avanti JXN-26 centrifuge housing a JA-25.50 rotor. Supernatant was first filtered through a 5 µm Acrodisc® syringe filter (Pall Corporation), and then the 5 µm filtrate was filtered through 0.45 µm EZFlow® syringe filters (Foxx Life Sciences).

The 0.45 µm filtrate was loaded onto a HisTrap™ FF 5 mL (Cytiva) equilibrated in insect lysis buffer. The HisTrap™ FF 5 mL column was washed with 15 CV of insect lysis buffer, 3 CV of Qb buffer (50 mM HEPES [pH 7.7], 1 M NaCl, 30 mM imidazole, 10% v/v glycerol, 5 mM BME), and 5 CV of insect lysis buffer. The column was then re-equilibrated using 5 CV of Qa buffer (50 mM HEPES [pH 7.7], 100 mM NaCl, 30 mM imidazole, 10% v/v glycerol, 5 mM BME). A HiTrap™ Q FF 5 mL (Cytiva), equilibrated in Qa buffer, was then directly coupled downstream of the HisTrap™ FF 5 mL column. The HisTrap™ FF 5 mL column was eluted using a gradient of 0% - 100% Ni elution buffer (50 mM HEPES [pH 7.7], 100 mM NaCl, 400 mM imidazole, 10% v/v glycerol, 5 mM BME) over 15 CV. After elution, the HisTrap™ FF 5 mL column was decoupled from the HiTrap™ Q FF 5 mL column. The HiTrap™ Q FF 5 mL column was washed with 5 CV of Qa buffer, and then the column was eluted using a gradient of 0% - 100% Qb buffer over 20 CV. Interestingly, $His_6$-TEV-$α_2^{SL}$ did not bind the HiTrap™ Q FF 5 mL column (after elution of the HisTrap™ FF 5 mL column) under the purification conditions, but contaminants eluted from the HisTrap™ FF 5 mL still bound and were eluted by the salt gradient. $His_6$-TEV-IRBIT bound to the Q column and a large peak was seen during the gradient elution.

Purity of peak fractions from the Q column elution, wash steps, and lysis were assayed by SDS-PAGE, and purest fractions were then pooled and concentrated using Amicon® Ultra-15 Centrifugal Filter Units (30 kDa MWCO for $His_6$-TEV-$α_2$ and 50 kDa MWCO for $His_6$-TEV-IRBIT) spun at 4000 x *g* to a volume of ≤2 mL, and then filtered through a 0.22 µm EZFlow® syringe filter. Filtered protein was then loaded onto a HiLoad 16/600 Superdex pg SEC column equilibrated in 2 CV of S200 buffer (50 mM HEPES, 300 mM KCl, 15 mM $MgCl_2$, 10% v/v glycerol), and protein was eluted over 1.5 CV of S200 buffer supplemented with 1 mM DTT. The purity of peak fractions from the SEC column was assayed by SDS-PAGE, and purest fractions were pooled and concentrated using Amicon® Ultra-15 Centrifugal Filter Units spun at 4000 x *g*.

The concentration of $His_6$-TEV-α monomer was determined by $A_{280}$ measurements using the $ε_{280}$ value of 120440 $M^{-1}$ $cm^{-1}$ and 92020 Da. The concentration of the $His_6$-TEV-IRBIT monomer was determined by $A_{280}$ measurements using the $ε_{280}$ value of 74760 $M^{-1}$ $cm^{-1}$ and 62667 Da. In the modified S200 buffer supplemented with 1 mM DTT, $His_6$-TEV-$α_2$ was typically concentrated to ~60-70 µM monomer, and $His_6$-TEV-IRBIT to ~100-120 µM monomer, with minor aggregates that were removed by filtering the protein through a 0.22 µm EZFlow®

syringe filter. Purification tags were not cleaved off. Pure protein aliquots were flash frozen in $LN_2$ and stored at -80 °C in S200 buffer supplemented with 1 mM DTT. Typical yields of proteins were ~5 mg from 1 billion Hi5 cells for human $His_6$-TEV-$α_2^{SL}$ subunit, ~7 mg from 1 billion Hi5 cells for $His_6$-TEV-$IRBIT^{WT}$.

#### ***Mass photometry***

Mass photometry measurements of $His_6$-TEV-IRBIT (IRBIT), $His_6$-TEV-$α_2$ (α subunit), and the complex between IRBIT and the α subunit were performed using a OneMP (Refeyn) instrument. All movies were collected for a length of 60 s using the Acquire MP software, and Discover MP was used to analyze the movies and extract molecular weights. Objective focusing was either done manually or with the “droplet dilution” function on the AcquireMP software. A calibrant mix composed of 1 μM beta amylose (Sigma Aldrich) monomer and 0.3 μM thyroglobulin dimer was used to generate the standard curve; this calibrant mix was then diluted 1:10 – 1:20 fold into MP-EM buffer (50 mM HEPES [pH 7.6], 100 mM KCl, 15 mM $MgCl_2$, 2.5% v/v glycerol) on the silicon gasket. The dilution with best resolved peaks was used to make the standard curve using the DiscoverMP software.

To examine the oligomeric state of $His_6$-TEV-IRBIT (Fig 2B), a 10 μL **IRBIT incubation** composed of 7.23 μM $His_6$-TEV-$IRBIT^{WT}$ in S200 buffer (50 mM HEPES [pH 7.6], 100 mM KCl, 15 mM $MgCl_2$, 5% v/v glycerol) was incubated at RT for 10 min. The sample was prepared for data acquisition by carrying out a 1:10 dilution of the **IRBIT incubation** into S200 buffer, with then a 1:4 dilution (final concentration of $His_6$-TEV-$IRBIT^{WT}$ monomer was ~180 nM) of the previous 1:10 dilution being carried out on the silicon gasket immediately prior to movie recording.

To examine the condition under which an $α_6$-dATP complex is formed (Fig 2C), a 10 μL **ring mix** reaction composed of 5 μM α, 100 μM dATP, and 1 mM CDP in 1X EM-MP buffer was incubated at 37 ºC for 10 min. The sample was prepared for data acquisition by carrying out two 1:20 serial dilutions of **ring mix** into MP-EM buffer (final concentration of α monomer was 12.5 nM) supplemented with 100 μM dATP and 1 mM CDP, with the second dilution being carried out on the silicon gasket immediately prior to movie recording.

To investigate the stoichiometry of IRBIT with the α subunit in the presence of dATP (Fig 2D, S2A-C), a sample was generated using the undiluted $α_6$-dATP **ring mix** as the source of the α subunit. A 10 μL **complex mix** composed of 100 μM dATP, and 1 mM CDP in MP-EM buffer with either 0.5 μM α + 0.5 μM IRBIT (Fig 2.*D*), 0.5 μM α + 0.75 μM IRBIT (Fig S3A), 0.5 μM α + 2.5 μM IRBIT (Fig S3B), or 2.5 μM α + 0.5 μM IRBIT (Fig S3C) was incubated at RT for 10 min. The **complex mix** was then diluted 1:8 directly on the gasket into MP-EM buffer supplemented with 100 μM dATP and 1 mM CDP prior to data acquisition.

#### ***Negative stain EM***

To observe the IRBIT oligomers alone, IRBIT was diluted to 241.9 nM in S200 buffer, without the addition of any nucleotides, to generate a sample suitable for negative stain EM (Fig S3A). The sample was applied to freshly glow discharged negative stain grids immediately following dilution.

To observe the shape and size of the $α_6$-dATP complex alone (Fig S3B), a 10 μL **ring mix** composed of 5 μM α, 100 μM dATP, and 1 mM CDP in 1X MP-EM buffer was incubated at 37 ºC for 10 minutes. The **ring mix** was then diluted 1:30 (final protein concentration of α subunit was 166.7 nM) using 1X MP-EM buffer supplemented with 100 μM dATP and 1 mM CDP to generate the sample for negative stain EM. The sample was applied to freshly glow discharged negative stain grids immediately following dilution.

To visualize $α_6$-dATP:IRBIT complexes (Fig S3C-F), a negative stain EM sample was generated using the undiluted $α_6$-dATP **ring mix** as the source of α subunit. A 10 μL **complex mix** composed of 100 μM dATP, and 1 mM CDP in MP-EM buffer with either 0.5 μM α + 0.5 μM IRBIT (Fig S3C), 0.5 μM α + 0.75 μM IRBIT (Fig S3D), 2.5 μM α + 0.5 μM IRBIT (Fig S3E), or 0.5 μM α + 2.5 μM IRBIT (Fig S3F) was incubated at RT for 10 min. The **complex mix** was diluted using 1X MP-EM buffer supplemented with 100 μM dATP and 1 mM CDP to generate the sample for negative stain EM. Sample was applied to freshly glow discharged grids immediately following dilution.

Negative stain EM grids were prepared as previously described(1). Briefly, carbon-coated 300 mesh copper EM grids (Electron Microscopy Services) were glow discharged at -15 mA for 60s. An aliquot (2.5 μL) of the diluted **ring mix** or **complex mix** was applied to the grid and incubated on the grid for 45 s. The grid was then blotted manually using filter paper (Whatman, grade 40). The grid was then washed with 2.5 μL of 2% uranyl acetate three times. The third application of 2% uranyl acetate was incubated on the grid for 1 min prior to blotting, and then allowed to air dry prior to storage at RT in an LKB grid storage box (Electron Microscopy Sciences). Grids generated with $α_6$-dATP and $α_6$-dATP:IRBIT complex samples were imaged using an FEI Morgagni Transmission Electron Microscope with an 1kx1k AMT CCD camera operated at 80 kV at 20,000X – 32,000X magnification. Grids generated with IRBIT samples were imaged using an FEI Tecnai Spirit instrument openrated at 120 kV with an XR16 camera (AMT) operated at 120 kV at 49,000x magnification.

##### ***Rigid body refinement of IRBIT-RNR structure***

Rigid body refinements were done using $\alpha_2$ dimers from the deposited $\alpha_6$-dATP structure (PDB: 6AUI) (1). The $\alpha$ subunit sequence was numbered -19 to 792, with residues from the N-terminal His-tag contributing residues -19-0. Residues 1-743 (of 792) were used in the final model and dATP with the associated $Mg^{2+}$ ions. The rigid body refinements also included three copies of dimeric IRBIT. The deposited structure of IRBIT (UniProt ID: O43685-1, PDB:3MTG) (3) was modified to include missing flexible loops (residues 219-221 and residues 445-448) using AlphaFold3 (2). The sequence of IRBIT was numbered 1-530, but only residues 86-530 (of 530) were used in the final model. The first 85 residues are part of an intrinsically disordered region.

To begin modelling, one $\alpha_2$ dimer from $\alpha_6$-dATP structure was manually docked in the map using the fitinmap command in ChimeraX v1.3 (4). Using Phenix real-space refinement, the resulting model was subjected to one round of rigid body refinement, with each dimer refined as an individual body (5). One $\alpha_2$ dimer at a time was added using the same method above until one $\alpha_6$ hexamer ring was modelled. Then, the second $\alpha_6$ hexamer ring was manually docked in the map, and the resulting model was subjected to one round of rigid body refinement, with each hexamer refined as an individual body. Once both $\alpha_6$ hexamer rings were modelled into the map, one IRBIT dimer was manually docked in the map using the fitinmap command in ChimeraX v.1.3, and the resulting model was subjected to one round of rigid body refinement, with one IRBIT dimer refined as an individual body (4). One IRBIT dimer was added at a time using the same method above until all three IRBIT dimers were modelled. Coot was used to visualize the model after each round of refinement (6). The best isosurface level was selected either using the ChimeraX plugin calc_level_ChimeraX (7) or by manual inspection of the volume. Software used in the project was installed and configured by SBGrid (8).

### Figures

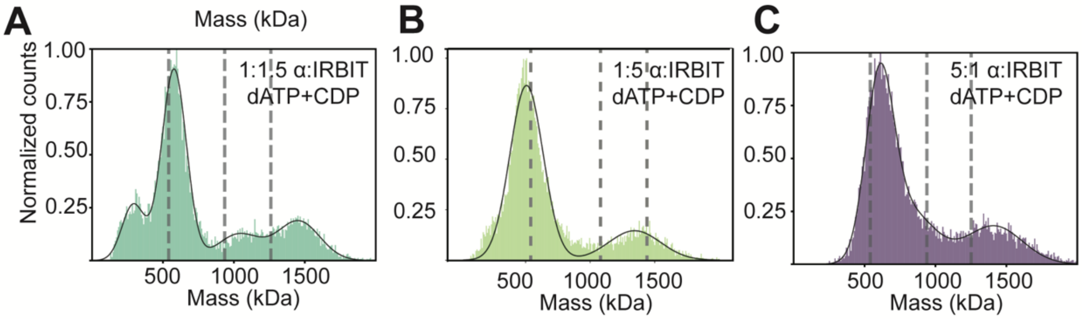


**Fig. S1.** Mass photometry using different ratios of IRBIT to $\alpha_6$-dATP and IRBIT. Histograms normalized counts vs molecular weight for mass photometry experiments with gaussian fits overlayed. **A.** α subunit was incubated with 1 mM CDP and 100 uM dATP prior to incubation with 1.5 equivalents of IRBIT. Dashed lines are drawn at 540 kDa, the mass of an $\alpha_6$-dATP hexamer, 900 kDa, the mass of $\alpha_6$-dATP$(IRBIT_2)_3$, and 1260 kDa, the mass of $\alpha_6$-dATP$(IRBIT_4)_3$. An α-IRBIT complexes appear to form but the complexes are not at the expected molecular weights (**Fig. 2**). The peak below 500 kDa is smaller in (**A**) than in **Fig. 2D**. This peak could be due to uncomplexed $\alpha_2$ (180 kDa) or uncomplexed IRBIT (120-240 kDa) or both. **B.** α subunit was incubated with 1 mM CDP and 100 uM dATP prior to incubation with five-fold molar excess of IRBIT. Dashed lines are drawn as in (**A**). One major peak is now observed above 540 KDa and below 1500 kDa. Although this peak could be $\alpha_6$-dATP$(IRBIT_4)_3$ at 1260 kDa, the heterogeneity of the sample complicated the analysis. **C.** Five-fold excess of α subunit was incubated with 1 mM CDP and 100 uM dATP prior to incubation IRBIT. Dashed lines are drawn as in (**A**). As in (**B**), one major peak is present above 540 KDa and below 1500 kDa. This molecular weight associated with this peak is not consistent with any of the predicted complexes.

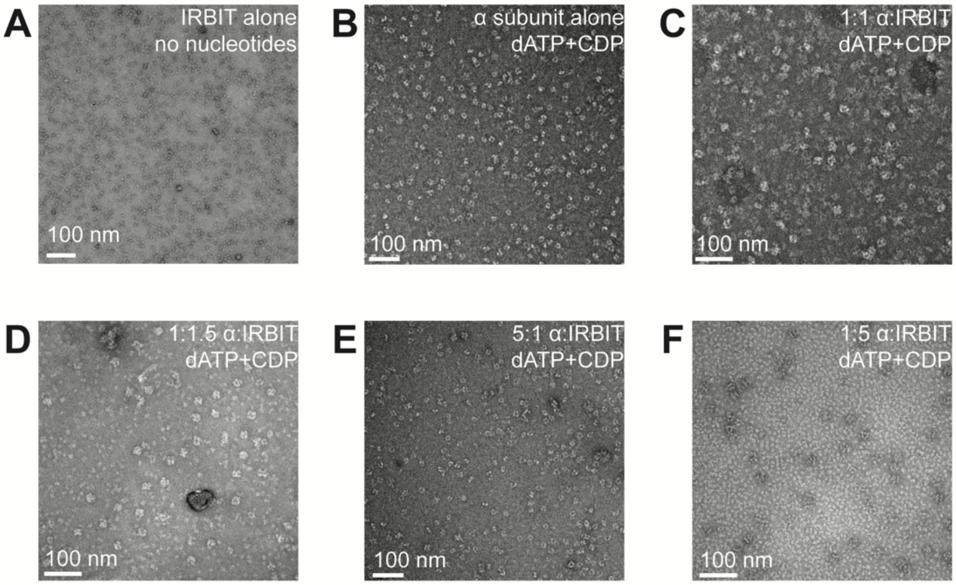


**Fig. S2.** Negative stain EM provides further evidence that IRBIT and $\alpha_6$-dATP forming a complex. **A.** Representative micrograph of a grid made using IRBIT with no nucleotides present. The final concentration of IRBIT monomer on the grid was 241.9 nM. IRBIT particles are visible by negative stain, although it is not possible to tell dimers and tetramers apart. **B.** Representative micrograph of grid made using α subunit incubated with 1 mM CDP and 100 μM dATP. The final concentration of the α subunit monomer on the grid was 166.7 nM. The $\alpha_6$-dATP particles are easily discernable. **C.** Representative micrograph of grid made with $\alpha_6$-dATP rings incubated with equimolar IRBIT. The final concentrations of proteins for the grid were 255.6 nM α subunit monomer and 241.9 nM IRBIT monomer. **D.** Representative micrograph of grid made with $\alpha_6$-dATP rings incubated with 1.5-fold molar excess of IRBIT. The final concentrations of proteins for the grid were 166.7 nM α subunit monomer and 241.9 nM IRBIT monomer. Both panel (**C**) and panel (**D**) show the formation of particles that look different from those present in grids that show the $\alpha_6$-dATP rings alone (B). **E.** Representative micrograph of grid made with $\alpha_6$-dATP rings incubated with IRBIT and five-fold molar excess of α subunit monomer. The final concentrations of proteins on the grid were 255.6 nM α subunit monomer and 48.4 nM IRBIT monomer. **F.** Representative micrograph of grid made with $\alpha_6$-dATP rings incubated with α subunit monomer and five-fold molar excess of IRBIT. The final concentrations of proteins for the grid were 166.7 nM α subunit monomer and 806.5 nM IRBIT monomer. Both panel (**E**) and (**F**) show the formation of particles that look different from those present in grids that show the $\alpha_6$-dATP rings alone but are more difficult to find than with lower molar ratios of IRBIT. In the case of panel (**E**), this is likely due to the low concentration of IRBIT, and in the case of panel (**F**), there is likely too much background signal from the high concentration of IRBIT.

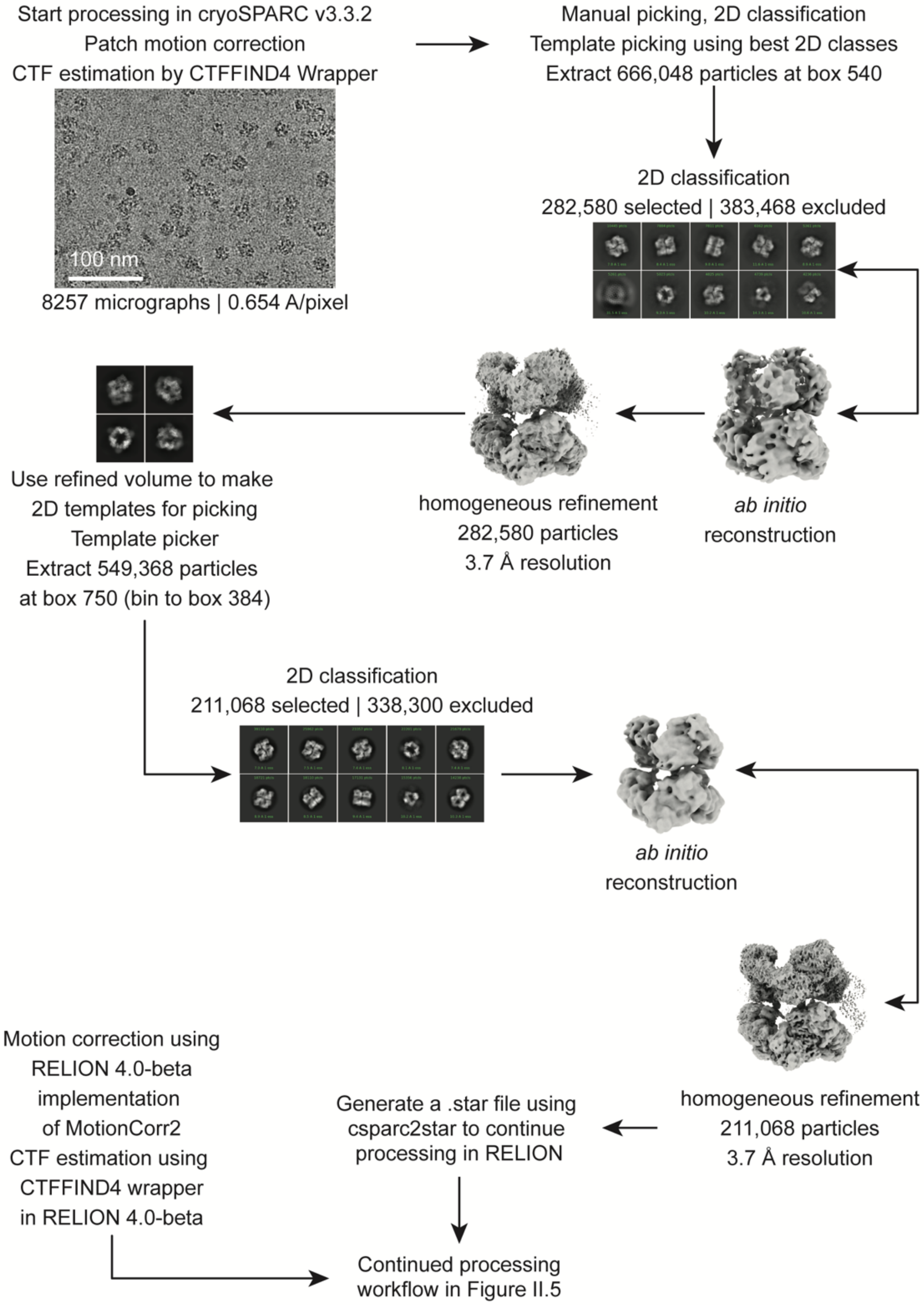


**Fig. S3.** CryoSPARC EM processing workflow for dataset A. Dataset was collected on a sample generated with 1:1 α:IRBIT.

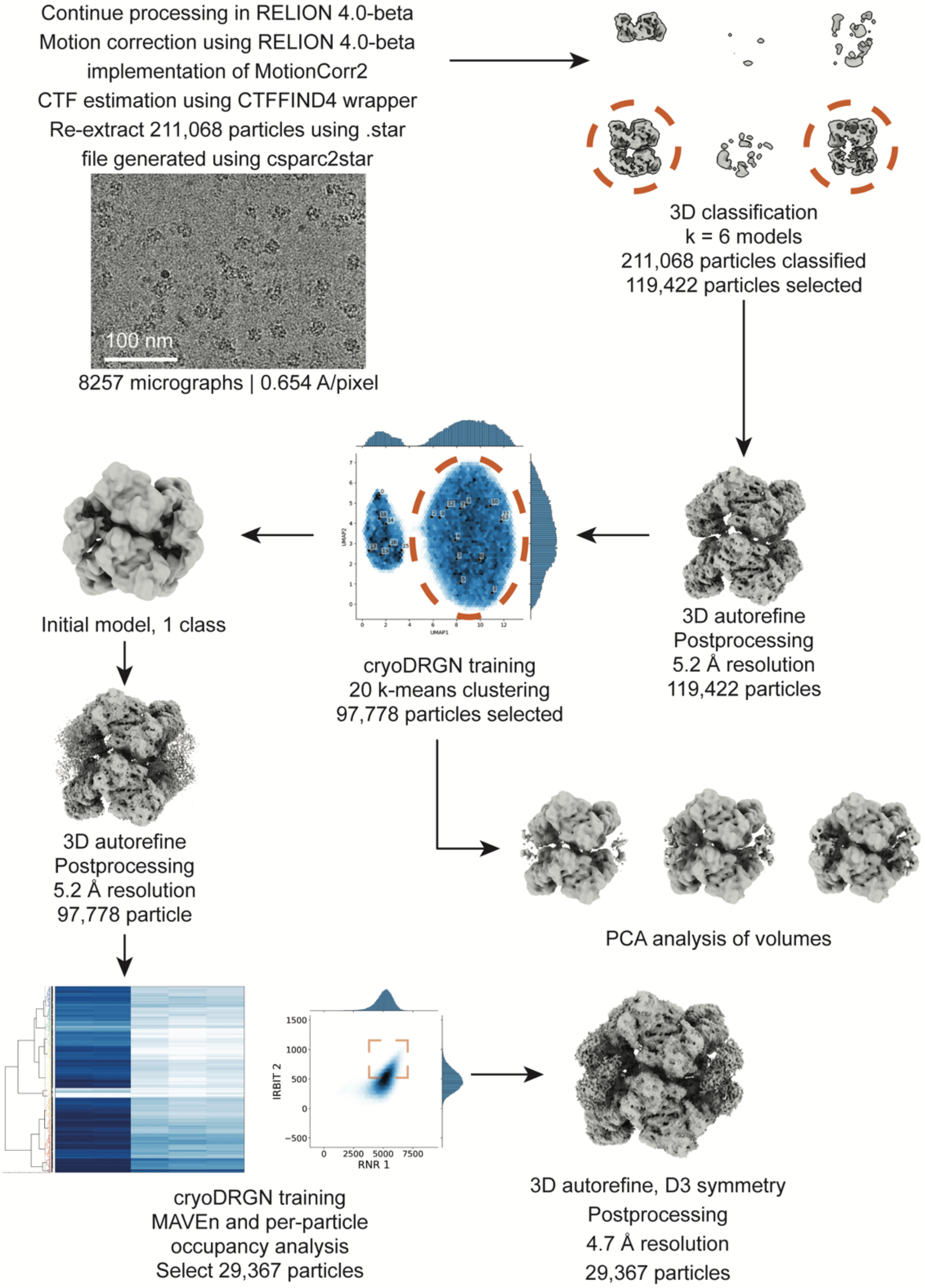


**Fig. S4.** RELION and cryoDRGN EM processing workflow. Dataset was collected on a sample generated with 1:1 α:IRBIT. No symmetry was imposed unless otherwise noted.

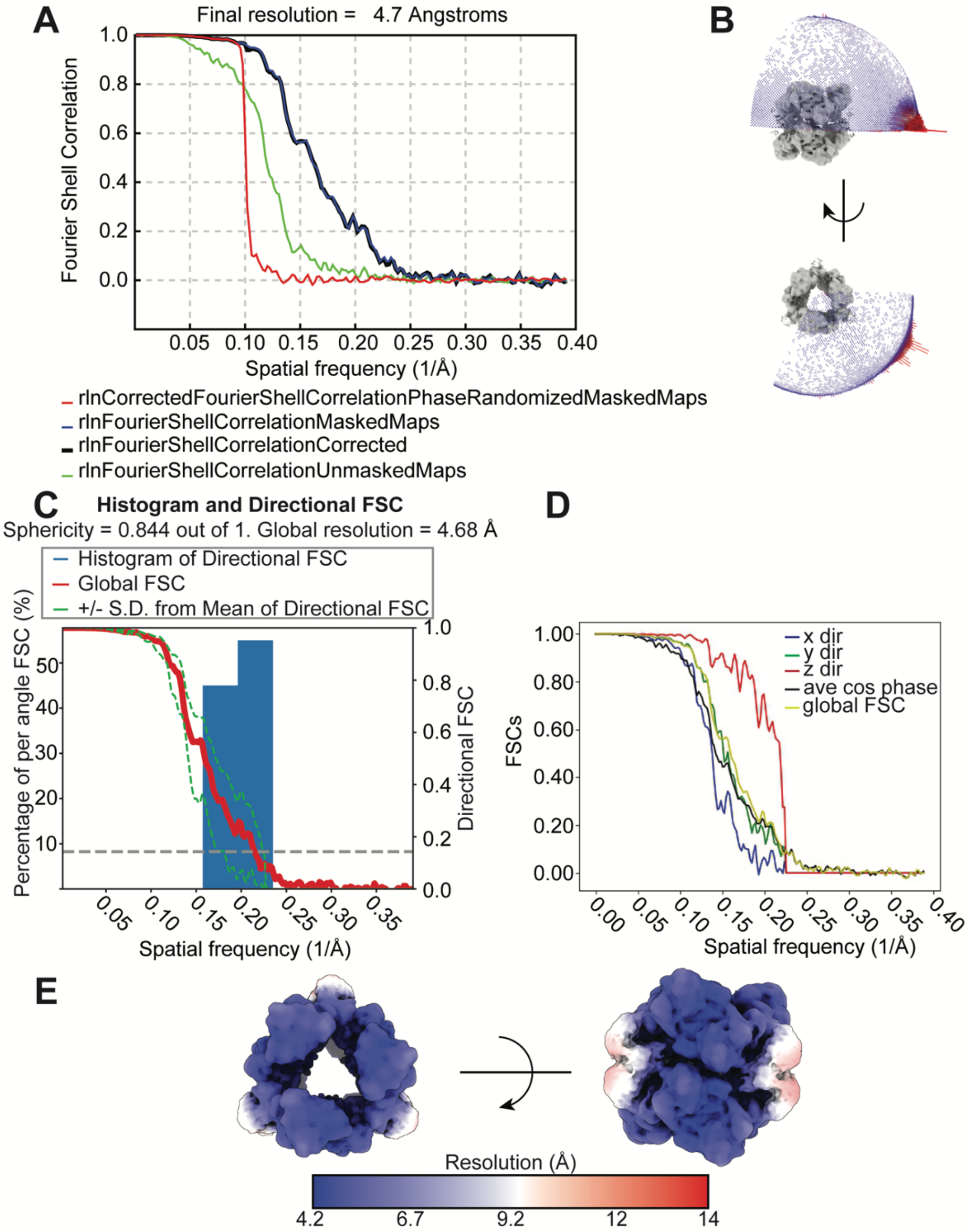


**Fig. S5.** Summary of statistics for final reconstruction of IRBIT-HsRNR complex. **A.** The fourier schell correlation (FSC) vs spatial frequency for the final reconstruction, with the resolution reported above the plot as the resolution at an FSC of 0.143. **B.** The angular distribution of the reconstrution. **C.** The results from the 3DFSC server. The sphericity for the reconstruction is 0.844. **D.** Directional FSCs from the 3DFSC server. **E.** Local resolution of the final reconstruction.

**Table S1: Sample preparation, data collection, volume reconstruction details, and refinement details**

| **Sample preparation** | |
| --- | --- |
| Sample | 1:1 α:IRBIT |
| Plunging instrument and cryogen used | Vitribot Mk IV, liquid ethane |
| Plunging parameters | 95% humidity, 4 ºC, blot time = 5 s |
| Grids used | Quantifoil R1.2/1.3 Cu 300 Mesh |
| Glow discharge parameters | -15 mA, 60 s on |
| Buffer components in incubations plunged | 50 mM HEPES, 100 mM KCl, 15 mM $MgCl_2$, 2.5% (v/v) glycerol, 1 mM CDP, 100 µM dATP |
| Protein concentration in incubation | 6 µM α subunit<br>6 µM IRBIT |
| Screening microscope | Talos Arctica G2 |
| Acceleration voltage (kV) | 200 |
| Screening magnification | 73,000x |
| Screening defocus (µm) | -2 |

| **Data collection parameters** | |
| --- | --- |
| Dataset | 1:1 α:IRBIT |
| Microscope | Titan Krios G3i |
| Camera | K3 Gatan Direct Electron Detector |
| Acceleration voltage (kV) | 300 |
| Spherical aberration (mm) | 2.7 |
| Recording mode | Counting |
| Magnification | 130,000x |
| Pixel size (Å/pixel) | 0.654 |
| Defocus series (µm) | -0.03 to -2.0 |
| Frames per movie | 50 |
| Exposure time (s) | 1.2 |
| Total exposure ($e^-/Å^2$) | 52.46 |
| Total micrographs collected | 8,257 |
| Collection software | EPU |
| Micrographs used for processing | 8,257 |
| Total extracted particles | 549,368 |

| **Reconstructions** | |
| --- | --- |
| Datasets used | 1:1 α:IRBIT |
| Reconstructions | $(α_6\text{-dATP})_2(\text{IRBIT}_2)_3$ complex |
| Software used for preprocessing and particle picking | cryoSPARC<br>v 3.2.2 |
| Software used for 2D classification and initial reconstructions | cryoSPARC<br>v 3.2.2 |
| Software used for 3D classifications and subsequent refinements | RELION<br>4.0-beta |
| Software used for analysis of heterogeneity | cryoDRGN<br>v0.3.4 |
| Final number of refined particles | 29,367 |

| | |
|---|---|
| Symmetry imposed | D3 |
| Resolution of unmasked map (Å) | 7.11 |
| Resolution of masked map (Å) | 4.72 |
| FSC threshold | 0.143 |
| Local resolution range (Å) | 4.18 – 14.00 |

**Movie S1: The IRBIT tetramer as predicted from crystal contacts is incompatible with binding to the stacked pair of $\alpha_6$-dATP rings.** Movie 1 shows the fit of the IRBIT dimer (maroon and pink monomers) into the EM map. As the movie progresses, the fit of two stacked $\alpha_6$-dATP rings (dark green and cyan) to the EM map is shown, revealing the close positioning of the IRBIT dimers to the rings. Finally, the movie shows that IRBIT tetramers are not a good fit to the EM map due to clashes with the $\alpha_6$-dATP rings.

**Movie S2: The distance between $\alpha_6$-dATP rings decrease as a function of increasing IRBIT dimer occupancy.** Ten cryoDRGN volumes sampled along the first principal component show increasing occupancy of IRBIT concomitantly with decreasing distance between the two $\alpha_6$-dATP rings.

#### SI references


1. E. J. Brignole *et al.*, 3.3-Å resolution cryo-EM structure of human ribonucleotide reductase with substrate and allosteric regulators bound. *eLife* **7**, e31502 (2018).
2. J. Abramson *et al.*, Accurate structure prediction of biomolecular interactions with AlphaFold 3. *Nature* **630**, 493-500 (2024).
3. M. Wisniewska *et al.*, Data from "Crystal structure of human S-adenosyl homocysteine hydrolase-like 1 protein". RCSB PDB. Available at https://doi.org/10.2210/pdb3mtg/pdb. Deposited 30 April 2010.
4. E. C. Meng *et al.*, UCSF ChimeraX: Tools for structure building and analysis. *Protein Sci.* **32**, e4792 (2023).
5. P. D. Adams *et al.*, PHENIX: a comprehensive Python-based system for macromolecular structure solution. *Acta Crystallogr. D. Biol. Crystallogr.* **66**, 213-221 (2010).
6. P. Emsley, K. Cowtan, Coot: model-building tools for molecular graphics. *Acta Crystallogr. D Biol. Crystallogr.* **60**, 2126-2132 (2004).
7. M. Carreira, *et al.* calc_level_ChimeraX. GitHub. github.com/mariacarreira/calc_level_ChimeraX. Deposited 10 Jan 2025.
8. A. Morin *et al.*, Collaboration gets the most out of software. *eLife* **2**, e01456 (2013).
